# Structural basis of photoconversion and multimerization of plant phytochrome B

**DOI:** 10.64898/2026.12.24.776695

**Authors:** Yuko Murayama, Kayoko Hayashi, Yoshiaki Kamiyama, Mie Goto, Mari Aoki, Yoshito Oka, Tomonao Matsushita, Shun-ichi Sekine

## Abstract

Phytochrome B (phyB) is a red/far-red photoreceptor/thermosensor that regulates plant light responses, including gene expression. Red light irradiation induces phyB photoconversion from the inactive Pr form to the active Pfr form, which translocates into the nucleus and forms liquid-like condensates called photobodies. Here we show that, upon photoconversion from Pr to Pfr, phyB autonomously assembles into a fibril-like multimer. Cryo-electron microscopy reconstruction reveals that, unlike Pr, all C-terminal domains, namely PAS1, Mod, PAS2, and HKRD, adopt parallel dimer configurations in Pfr, which stack into a right-handed helical structure. A conformational change of Mod into a helix bundle is critical for the parallel dimer configuration, and disruption of the Mod dimer interface abolished the fibril and photobody formation. These results provide a structural framework for the photoconversion from Pr to Pfr, followed by higher-order assembly underlying plant environmental sensing.

## Introduction

Plants have evolved multiple photoreceptors to sense and respond to changes in environmental light. Phytochromes are conserved dimeric proteins, which function as red/far-red photoreceptors and thermosensors, thereby transducing light signals for downstream gene regulation. The photosensory activity of phytochromes relies on a reversible photoconversion between the red-absorbing Pr form (inactive form) and the far-red-absorbing Pfr form (active form)^1–6^. Red-light irradiation induces the conversion of Pr to Pfr, which triggers the nuclear translocation of the phytochromes, where they regulate target gene expression^7–9^. This robust photoswitching property contributes to set the internal circadian clock, enabling plants to adapt to daily light/dark cycles and seasonal changes^10–12^. Phytochromes are also utilized as an optogenetic tool to control various biological processes^13–15^.

*Arabidopsis thaliana* possesses five phytochrome isoforms, phyA, phyB, phyC, phyD, and phyE, among which phyB has been the best characterized phytochrome. PhyB consists of the N-terminal photosensory module (PSM) and the C-terminal output module (OPM) comprising two Per/Arnt/Sim domains (PAS1 and PAS2), modulator (Mod), and a histidine kinase-related dimerization domain (HKRD)^16,17^ (Fig. 1a). The cryo-EM structure of phyB in the inactive Pr state revealed an antiparallel, “head-to-tail” dimer of PSMs, mediated by the PAS2 and HKRD domains^17^. In contrast, recent cryo-EM structures of phyB in the active Pfr state and a constitutively active phyB mutant (Y276H, phyB^YH^) show a conformational rearrangement within the PSM, yielding a parallel, “head-to-head” dimer of PSMs^18,19^. However, the C-terminal OPM was not resolved in these structures, leaving the entire architecture and oligomerization state of active phyB unclear.

**Figure 1.**
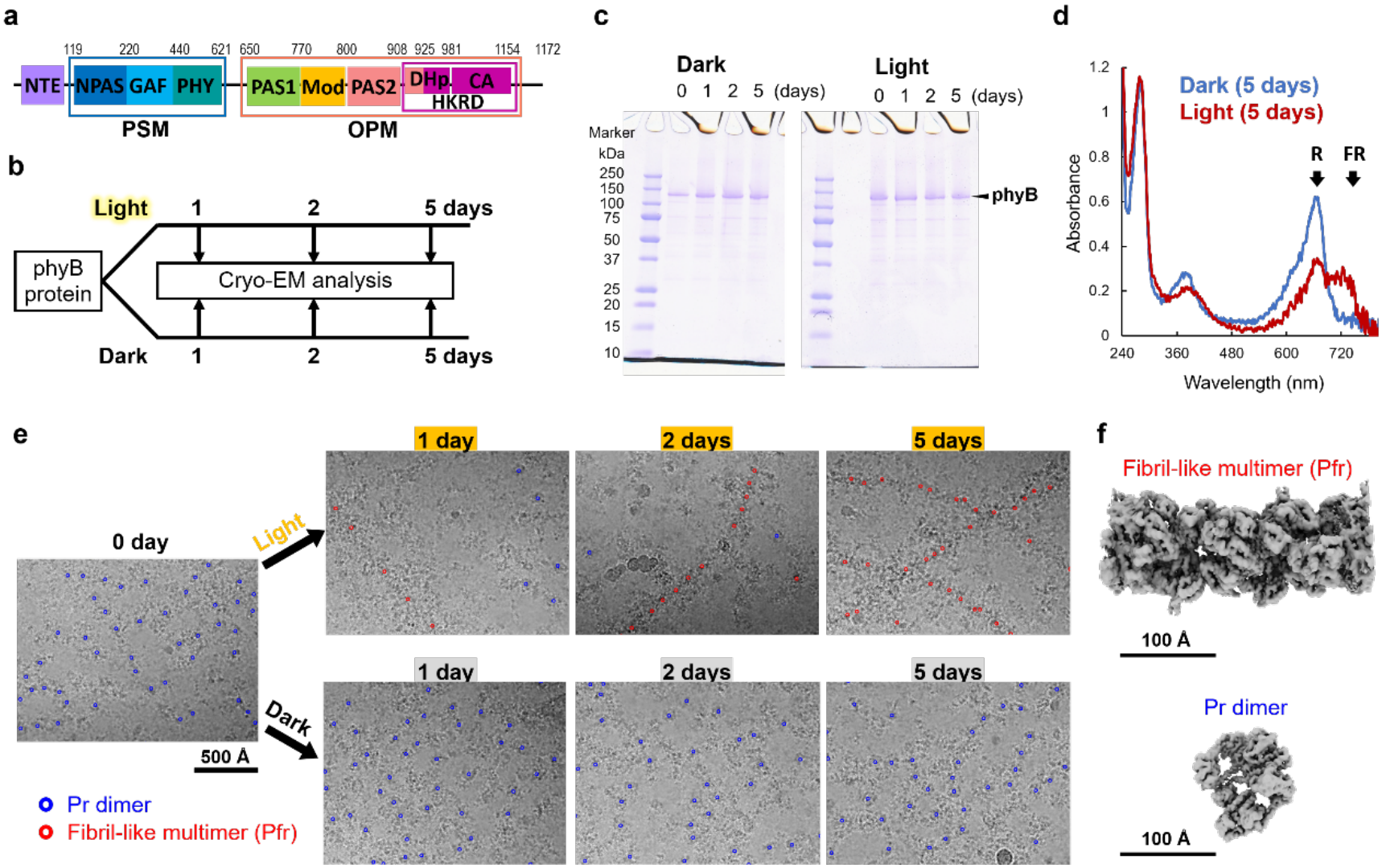
Light-dependent formation of phyB fibril-like multimers. **a** Domain architecture of *Arabidopsis thaliana* phyB. **b** Schematic of the sample preparation workflow. **c** SDS-PAGE analysis of phyB after incubation under dark or light conditions for the indicated times. **d** Absorption spectra of phyB after incubation at 4 °C for 5 days under dark or light conditions. **e** Representative cryo-EM micrographs of phyB immediately after purification (day 0) and after incubation at 4 °C under dark or light conditions for 1, 2, or 5 days. Blue and red dots indicate particles classified as Pr-state dimers and fibril-like multimers (Pfr), respectively. **f** Cryo-EM density maps of the fibril-like phyB multimer (Pfr) obtained from the 5-day light-incubated sample and the phyB dimer (Pr) obtained from the 5-day dark-incubated sample.

Upon activation, phyB translocates from the cytoplasm to the nucleus, where it forms dynamic subnuclear speckles known as photobodies^7,8,20,21^. Photobodies arise through liquid-liquid phase separation of biomolecular condensates containing phyB and its interacting partners^22,23^. The photobody formation depends on the C-terminal OPM of phyB^24–26^. Photobodies participate in diverse cellular processes, including protein sequestration, stabilization, degradation, and transcriptional regulation^24,27–30^. Their dissolution during thermal reversion of Pfr to Pr underscores importance of photobodies in the thermosensory function of phyB^31–33^. Despite their central role in phyB signaling, structural basis underlying phyB-driven molecular assembly remains largely unknown.

In the present study, we demonstrate that the Pfr form of phyB (phyB-Pfr) forms a fibril-like structure mediated by its C-terminal OPM. This structure reveals the entire architecture of the phyB-Pfr and provides molecular insights into the phyB multimerization to drive photobody formation.

## Results

### The Pfr form of phyB forms fibril-like structures

To investigate the structure of phyB-Pfr, we prepared recombinant protein of *Arabidopsis thaliana* phyB. We co-expressed *A. thaliana* phyB in *Escherichia coli* with heme oxygenase (HO1) and phytochromobilin:ferredoxin oxidoreductase (HY2), which together produce the chromophore phytochromobilin (PΦB)^34^ (Supplementary Fig. 1a). The purified phyB protein exhibits photoconversion from Pr to Pfr. The Pr form shows a spectrum with an absorption maximum near 660 nm, while illumination by red or white light increases absorption around 730 nm, which is characteristic of the Pfr form (Supplementary Fig. 1c). The red and white lights gave similar absorption spectra, although the response to white light is slower than that to red light (Supplementary Fig. 1c,d). In the following experiments, we employed white light, as white light gave a comparable extent of Pfr conversion while maintaining an intact chromophore as evidenced by the constant absorption spectra and the chromophore retention, which was estimated by zinc-fluorescence analysis (Supplementary Fig. 2).

The phyB protein was subjected to the cryo-EM analysis immediately after purification (day 0) or after incubation for 1, 2, or 5 days at 4 °C under dark or light conditions (Fig. 1b). SDS-PAGE analysis showed that the phyB protein remained intact during incubation either in the dark or light conditions (Fig. 1c). The dark- and light-incubated samples maintained typical Pr and Pfr absorption spectra, respectively (Fig. 1d). Cryo-EM analysis of phyB (day 0) revealed particles corresponding to the Pr-state dimers. Single-particle reconstruction yielded the phyB-Pr structure at 3.6 Å resolution, which is similar to that reported previously^17^ (Fig. 1e,f and Supplementary Fig. 3, 4). We then analyzed samples incubated under light or dark conditions for 1, 2, and 5 days. Cryo-EM micrographs revealed a remarkable difference between the light- and dark-incubated samples (Fig. 1e and Supplementary Fig. 3). We found fibril-like structures in the micrographs of the light-incubated samples. The fibril-like structures became detectable at the 1-day time point, and their number and density became more prominent at later time points. We performed single-particle reconstruction of the 5-day light-incubated sample, and obtained a fibril-like multimeric structure of phyB-Pfr (Fig. 1f), which is described in detail below. By contrast, samples incubated in the dark conditions only contained particles corresponding to phyB-Pr, similar to that of the 0-day sample (Fig. 1f and Supplementary Fig. 5), and no fibril-like structure was observed. Thus, phyB assembles into fibril-like multimers in a light-dependent manner.

### Architecture of the phyB-Pfr fibrous multimer

Single-particle reconstruction of the 5-day light-incubated sample yielded a helical reconstruction of the fibril-like multimer at 3.1 Å resolution (Supplementary Fig. 6). The fibril is composed of multiple phyB-Pfr dimers, which are stacked to each other through the OPM to form a right-handed helical structure (Fig. 2a-c). Within the helical structure, the phyB molecule is oriented with the C-terminal domains inward, while the N-terminal domains outward (Fig. 2b). The helical core consists of the HKRD (DHp and CA subdomains) and PAS2 domains, which mediate interactions between the phyB-Pfr dimer units. The diameter of the helical core is approximately 120 Å, and the helix has a rise of approximately 28 Å and a twist of about 132° (Fig. 2c,d). Modulator (Mod), connecting PAS1 and PAS2 (residues 770–799), forms a helix bundle, which protrudes toward the periphery of the helical structure. The PAS1 dimer is located outside of the helix bundle. Including PAS1, the diameter of the helical structure is approximately 180 Å, which corresponds to the apparent fibril diameter observed in the micrographs (Fig. 1e and Fig. 2d). These observations suggest that the OPM of phyB-Pfr is responsible for the formation of the fibril-like multimer.

**Figure 2.**
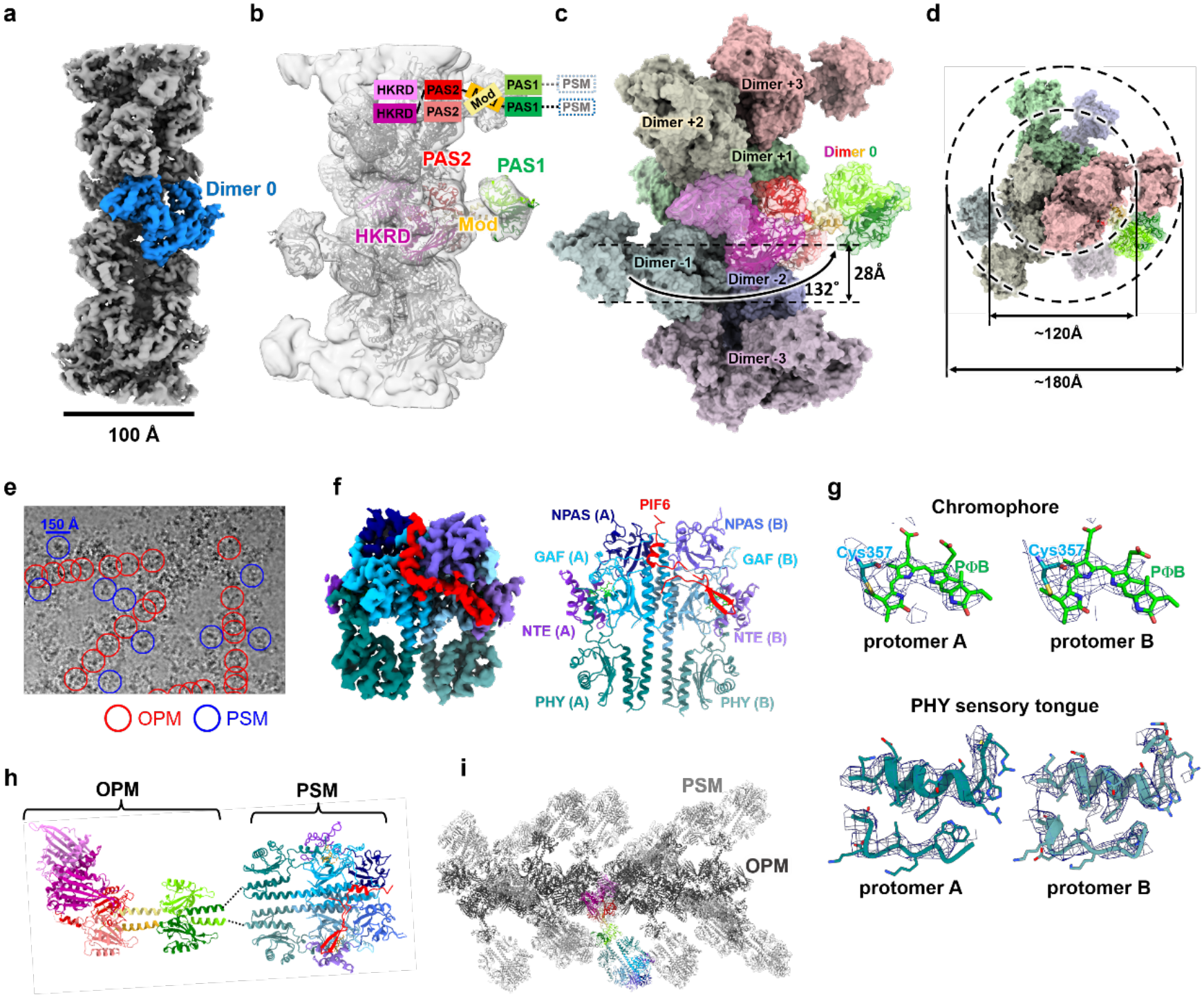
Structure of the OPM multimer and PIF6-stabilized PSM of phyB-Pfr. **a** Cryo-EM density map of the light-induced fibril-like multimer of phyB-Pfr. Density corresponding to the central dimer (dimer 0) is colored blue. **b** Gaussian low-pass filtering to 1.5 Å of the map in (a) reveals density corresponding to PAS1. A semi-transparent map is shown together with the structural model, with the dimer 0 colored by domains as in the scheme above. **c** Surface representation of the structure, with each dimer shown in a distinct color. Dimer 0 is displayed as in (b), with a semi-transparent surface overlaid on the cartoon model colored by domains. **d** View of the structural model along the z-axis. The diameters of the core (120 Å) and of the helix including PAS1 (180 Å) are indicated with dotted lines. **e** Representative cryo-EM micrograph of wild-type phyB incubated with PIF6N under light conditions for 2 days. Red circles indicate fibrillar particles (OPM multimer) and blue circles indicate particles corresponding to the PIF6N-associated PSM dimer (PSM/PIF6N). **f** Cryo-EM structure of the PSM/PIF6N complex at 3.7 Å resolution. Left, cryo-EM density map colored according to the corresponding structural model. Right, atomic model of the phyB PSM dimer bound to PIF6N shown as cartoon representations. Bilin chromophores are shown as sticks. **g** Cryo-EM density for the chromophore and PHY sensory tongue regions in the PSM/PIF6N structure. **h** Composite model of full-length phyB-Pfr bound with PIF6N. The model was generated by combining the experimentally determined PSM/PIF6N structure (panel f) with an OPM dimer from the experimentally determined fibril structure (panels a,b). Note that the orientation of the PSM dimer relative to the OMP dimer can vary, as they are connected by flexible linkers. **i** Composite full-length fiber model generated by extending the arrangement shown in panel (h) along the helical axis. The PSM dimers are protruded from the OPM-mediated fiber core. Model of the central dimer is colored as in panel (h).

We also analyzed the cryo-EM structure of the constitutively active mutant phyB^YH^ after 5-day incubation in the dark (Supplementary Fig. 7). Cryo-EM micrographs reveal multiple fibril-like structures similar to those observed for wild-type phyB in the light conditions (Supplementary Fig. 7c and 8). A 3.0-Å helical reconstruction of the phyB^YH^ fibril is virtually identical to the wild-type phyB-Pfr fibril (Cα RMSD = 0.54 Å). Thus, multimerization through OPM is likely to be a common feature of activated phyB.

### Structure of the PIF-associated multimer of phyB-Pfr

In the cryo-EM reconstruction of phyB-Pfr and phyB^YH^, density for the PSM part was weak probably due to its high flexibility. To visualize the PSM, we employed phytochrome-interacting factor (PIF), which mediates dimerization and stabilization of photoactivated PSM^18,19^. We incubated wild-type phyB with the N-terminal fragment (residues 1–141) of PIF6 (PIF6N) under light conditions (Supplementary Fig. 9a,b). Cryo-EM micrographs of the phyB-Pfr/PIF6N sample revealed both the OPM fibril-like structures and particles corresponding to the PSM/PIF6N complex, which are frequently observed adjacent to the fibrils (Fig. 2e and Supplementary Fig. 9c,d). Helical reconstruction of the fibril-like structures yielded an OPM-mediated multimer, similar to that observed for phyB-Pfr (without PIF) (Cα RMSD = 0.42 Å; Supplementary Fig. 10). A 3.7 Å reconstruction of the PSM/PIF6N particles reveals a “head-to-head” PSM dimer bound with a single PIF6N (Fig. 2f and Supplementary Fig. 11). This structure is similar to the previously reported structure of the PSM dimer in the Pfr state, associated with a PIF6 fragment (residues 1-100) (Cα RMSD = 0.7 Å)^18,19^.

Recent cryo-EM studies of bacterial phytochromes reported a Pr/Pfr heterodimer formed under ambient white light illumination^35,36^. In contrast, in the current PSM/PIF6N structure, both the PSM protomers exhibit clear densities for the bound chromophore and the PHY sensory tongue in an α-helical conformation, which are characteristic of the Pfr state (Fig. 2g). Therefore, the PSM in the phyB-Pfr multimer is in a Pfr/Pfr homodimeric state. The fact that the constitutively-active mutant phyB^YH^ forms similar multimer structures (Supplementary Fig. 7c and 8) may also support that the multimer is composed of active phyB homodimers.

The distribution of the PSM/PIF6N particles along the fibrils suggests that the N-terminal PSM of phyB-Pfr sprays out from the fibril core formed by the C-terminal OPM. By connecting the PSM/PIF6N structure to an OPM dimer from the fibril structure through the PHY-PAS1 linker, we generated a composite model of full-length phyB-Pfr associated with PIF6N (Fig. 2h). Extension of this arrangement along the helical axis generated a composite fibril model (Fig. 2i).

### Intermolecular interactions between the phyB-Pfr dimer units

Multiple phyB-Pfr dimers assemble into a helical structure through extensive inter-dimer interactions (Fig. 3 and Supplementary Fig. 12). HKRD primarily mediates these inter-dimer interactions, forming the backbone of the helical structure (Fig. 3a). PAS2 also participates in the inter-dimer interactions, while PAS1 does not. In the helical structure, each dimer (dimer 0) interacts with two dimers above and two dimers below along the helical axis (dimers +1, +2, −1, and −2) (Fig. 3b). Dimer 0 interacts more extensively with dimers +2 and −2 than dimers +1 and −1. Dimer 0 forms interfaces of approximately 1,100 Å² with dimer +2 and dimer −2, while it forms interfaces of approximately 500 Å² with dimer +1 and dimer −1. As a result, the phyB-Pfr dimers are arranged in a double-helical fashion in the fibril (Fig. 3a).

**Figure 3.**
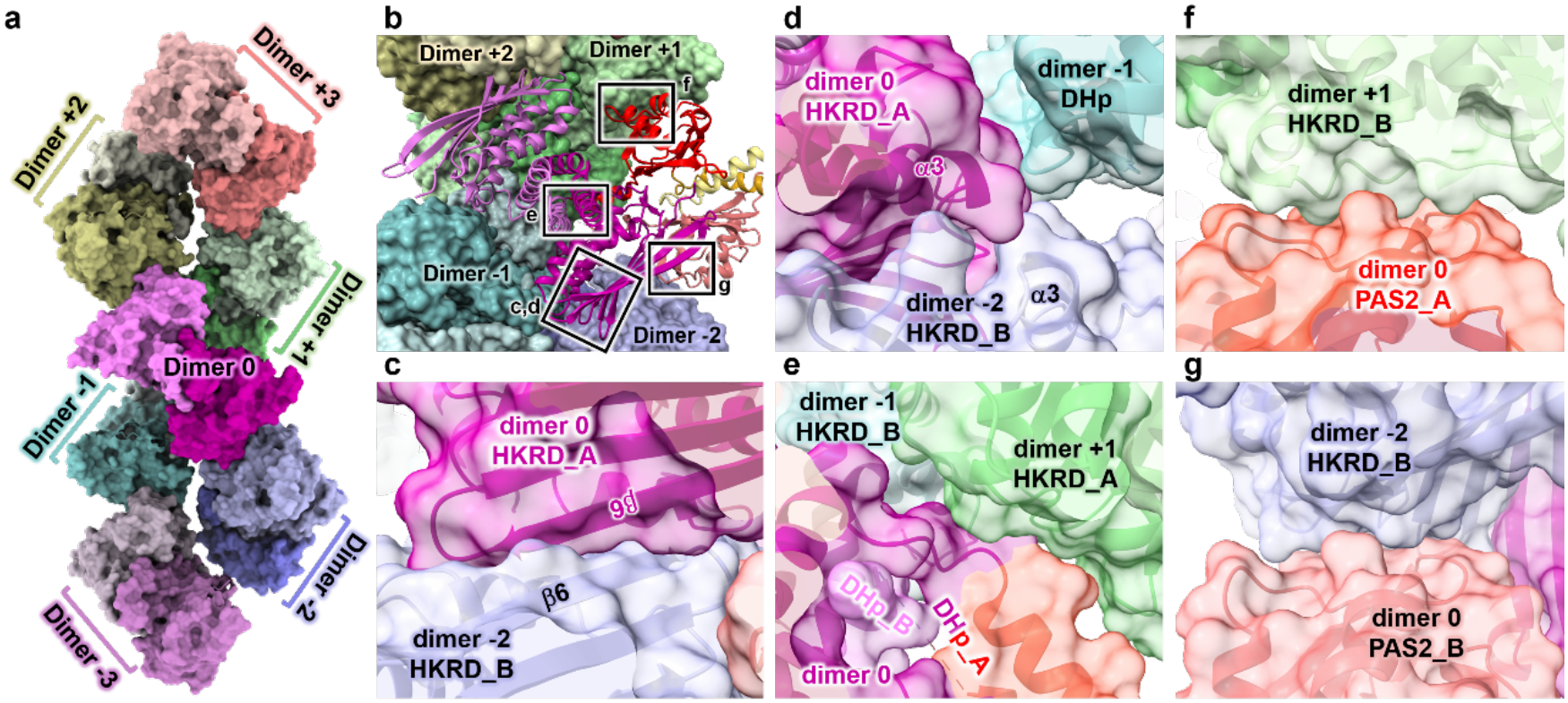
Inter–dimer interfaces in the phyB-Pfr multimer. **a** The HKRD domains in the multimer are shown in surface models, highlighting the double–helical architecture that forms the helical core. **b** Interaction network between dimer 0 and adjacent dimers along the helical axis. The central dimer (dimer 0) shown as cartoon model, with adjacent dimers (+1, +2, −1, −2) rendered as surfaces. **c** Antiparallel β–sheet formed by the CA β6 strands between dimer 0 and dimer −2. **d** Interactions mediated by the CA α3 region between dimer 0 and dimer −2. **e** Contacts at the DHp a1 region with the CA α3 regions of dimers −1 and +1. **f** Interactions between PAS2 (protomer A) and CA of dimer +1. **g** Interactions between PAS2 (protomer B) and CA of dimer −2.

The CA subdomain of HKRD forms inter-dimer β-sheets connecting the dimer units (Fig. 3a, c). While the CA β6 strand (residues 1133–1136) in one protomer (protomer A) of dimer 0 forms an antiparallel β-sheet with the same β6 strand in dimer −2 (protomer B) (Fig. 3c and Supplementary Fig. 12a), the CA β6 strand in the other protomer (protomer B) of dimer 0 forms an antiparallel β-sheet with the β6 strand in dimer +2 (protomer A). In addition to the β-sheet formation, the CA α3 regions (Glu1094–Phe1105) mediate interactions between dimer 0 (protomer A) and dimer −2 (protomer B) (Fig. 3d and Supplementary Fig. 12b) and between dimer 0 (protomer B) and dimer +2 (protomer A). These consecutive inter-dimer interactions connect alternating dimers, resulting in the double-helical arrangement of the phyB-Pfr dimers.

In addition, we observe several other inter-dimer interactions, which mediate the helical structure. The boundary region between HKRD and PAS2 (Arg920–Cys925) in dimer 0 (protomer A) contacts the α3 regions (Pro1098–Arg1102) of dimer −1 (protomer B) and dimer +1 (protomer A) (Fig. 3e and Supplementary Fig. 12c). PAS2 in dimer 0 (protomer A, regions Met843–Pro847 and Phe874–Gly878) contacts CA in dimer +1 (protomer B, regions Glu989–Arg997) (Fig. 3f and Supplementary Fig. 12d). In contrast, the same region of PAS2 in protomer B contacts the CA β sheet (β4–β7) in dimer −2 (protomer B) (Fig. 3g and Supplementary Fig. 12e).

### Conformational change in the OPM between the Pr and Pfr states

The availability of structures representing both inactive and active phyB states allows for a comparison of the OPM structures between the two states. Superimposition of the Pr-state dimer with the current Pfr-state dimer reveals substantial conformational changes within the OPM (Fig. 4a,b).

**Figure 4.**
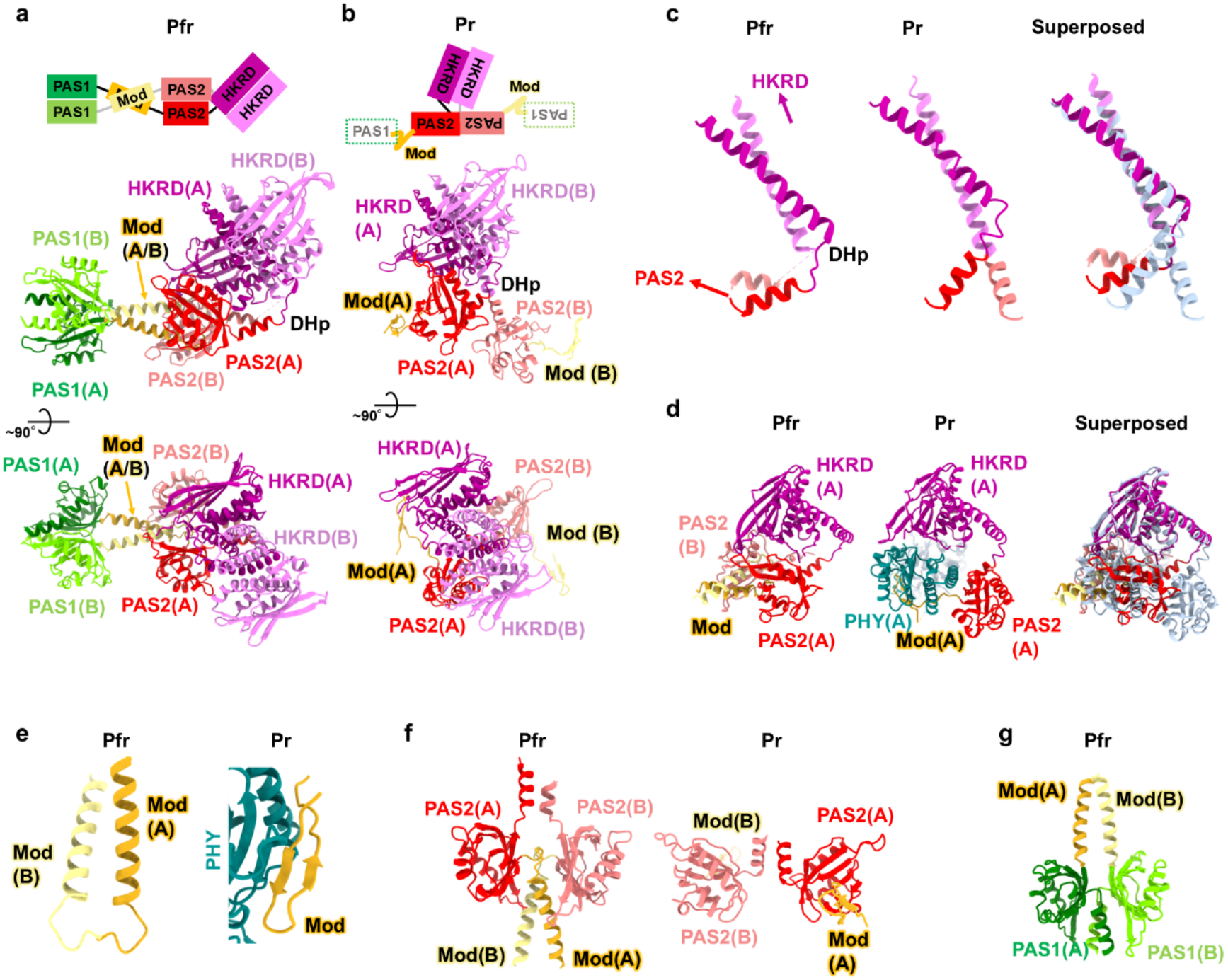
The OPM structure of phyB-Pfr and difference from phyB-Pr. **a** Schematic and cartoon representations of the OPM of the phyB-Pfr dimer viewed from two orientations. **b** Structures of PAS2, Mod, and HKRD from the Pr–state dimer (PDB 7RZW), oriented to match the HKRD orientation in (a). **c** The DHp α1 helices: left, Pfr-state; middle, Pr–state; right, structural superposition aligned on the HKRD side (residues 927–950). The corresponding density map is shown in Supplementary Fig. 13b. **d** Left, intra–dimer interaction between HKRD and PAS2 in the Pfr-state; middle, interaction between HKRD and the PHY domains in the Pr–state; right, structural superposition aligned with HKRD (residues 927–1140). **e** The modulator (Mod): left, the Mod helix–bundle in the Pfr-state; right, the β–hairpin modulator loop in the Pr–state and its interaction with the PHY domain. **f** The PAS2 domains: left, Pfr-state; right, Pr–state. **g** The PAS1 dimer in the Pfr-state.

In phyB-Pfr, HKRD (residues 925–1154) forms a parallel dimer similar to that in phyB-Pr (Cα r.m.s.d. = 1.2 Å; Supplementary Fig. 13a). However, both of the DHp α1 helices connecting HKRD and PAS2 are sharply bent and split into two helices: one on the HKRD side (residues 927–954) and the other on the PAS2 side (residues 909–920 in protomer A; residues 909–916 in protomer B) (Fig. 4c and Supplementary Fig. 13b). As a result, the HKRD dimer is tilted toward the PAS2 dimer, with an angle of approximately 60°. This bending is asymmetric, and only HKRD in protomer A contacts the PAS2 dimer and the base of the Mod helix bundle (Fig. 4a,d). The tip of the β hairpin (Gln1075–Phe1080) of CA is bent and interacts with PAS2 and Mod (Supplementary Fig. 13c,d). This is in a stark contrast with that the same face of HKRD interacts with the PHY domain within PSM in phyB-Pr (Fig. 4d).

Another prominent difference is in the drastic morphological change in Mod (residues 770– 799), which is a linker connecting PAS1 and PAS2 (Fig. 4e and Supplementary Fig. 13e). In phyB-Pr, Mod adopts a β-hairpin structure (modulator loop) and interacts with the PHY domain within PSM to stabilize the Pr state (Fig. 4e, right). In contrast, Mod assumes an α-helix in phyB-Pfr, and two Mod helices form a parallel helix bundle (Fig. 4e, left). The PAS2 domains in protomers A and B pack to Mods in protomers B and A, respectively, forming a parallel PAS2 dimer (Fig. 4f). The PAS2 arrangement in phyB-Pfr differs from that in phyB-Pr, in which the PAS2 domains are apart from each other and mediate the “head-to-tail” dimerization of PSMs (Fig. 4f). At the N-terminal side of the Mod helix bundle, two PAS1 domains, which were not visible in the phyB-Pr structure^17^, form a parallel dimer similar to the PAS2 dimer (Fig. 4g). Two α helices (residues 650–660) analogous to the Mod helices form a helix bundle, which serves as the interface of the PAS1 dimer. Thus, phyB-Pfr includes tandemly arranged parallel dimers of PAS1, Mod, PAS2, and HKRD (*i.e.,* a parallel dimer of OPM, Fig. 4a). The OPM parallel dimer may be directly connected to the “head-to-head” dimer of activated PSM, as described above.

### The OPM parallel dimer formation is crucial for multimerization and photobody formation

The Mod helix bundle is mediated by several hydrophobic residues in Mod. Among these, Tyr787 not only participates in the helix bundle, but also interacts with Glu812 in PAS2, thereby playing a pivotal role in the formation of the OPM parallel dimer in phyB-Pfr (Fig. 5a and Supplementary Fig. 13e). To examine the importance of the OPM parallel dimer formation in the phyB multimerization, we conducted mutational analysis of Tyr787 (Fig. 5b). We introduced a mutation of Tyr787 to Asp (Y787D) into the constitutively active phyB^YH^ (Y276H), and examined fibril formation. While the phyB^YH^ protein formed fibril-like structures after 5-day incubation in the dark, the phyB^YH^ protein containing the Y787D mutation (Y276H/Y787D) exhibited no fibril formation (Supplementary Fig. 7). Therefore, the OPM parallel dimer formation is critical for the multimer assembly.

**Figure 5.**
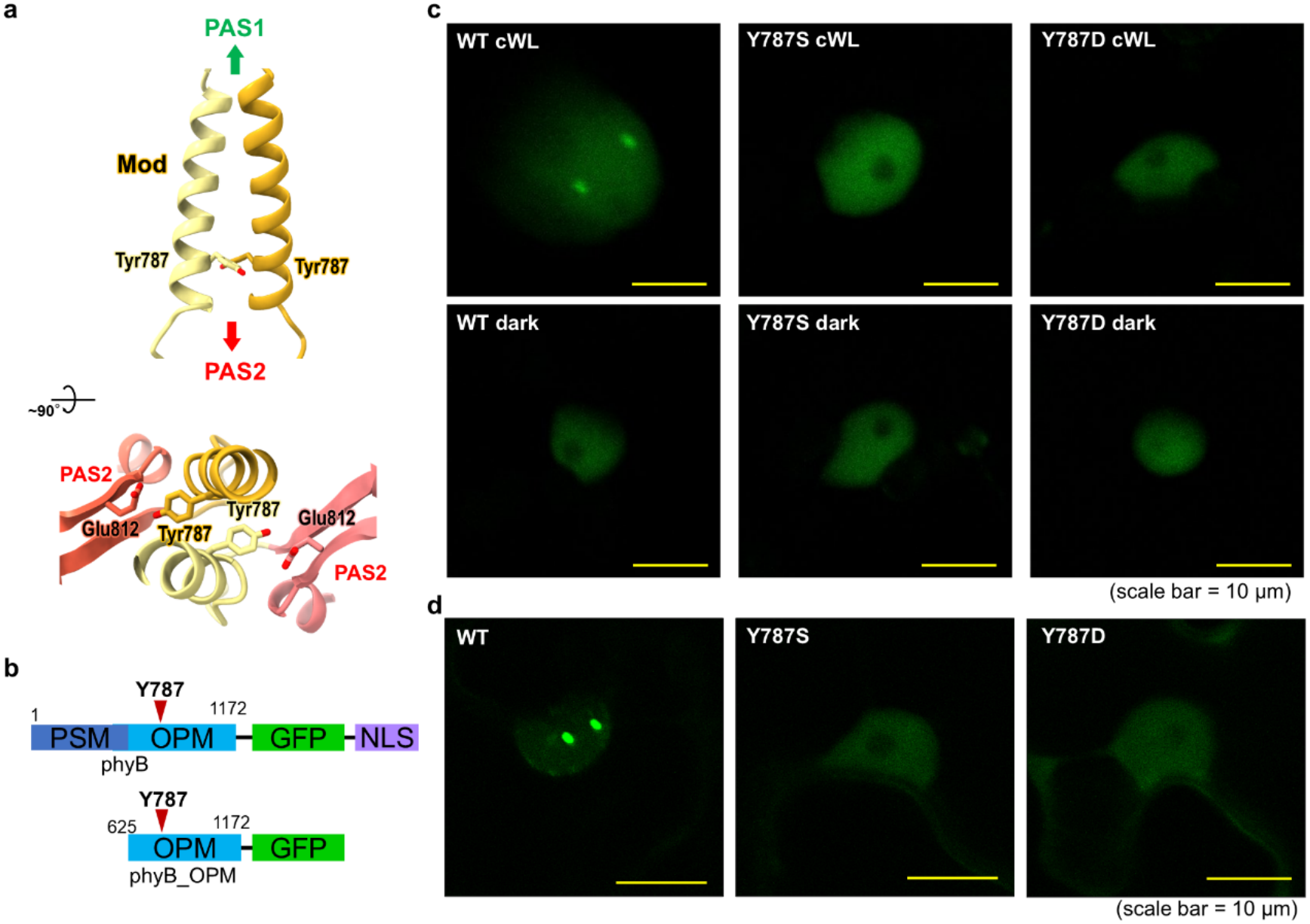
The OPM parallel dimer formation is critical for photobody formation. **a** Structure of the Mod helices in phyB-Pfr. Side chains of Tyr787 and Glu812 are shown in stick models. **b** Schematic representation of the constructs used for cellular analyses. **c** Confocal microscopy analysis of nuclear photobody formation under continuous white light (cWL) or darkness (dark) for the full-length phyB-GFP-NLS. Representative confocal images showing nuclear GFP fluorescence are presented. **d** Confocal microscopy analysis of the phyB_OPM-GFP (residues 625-1172).

We also examined the effect of the Tyr787 mutation on the photobody formation. PhyB fused with the green fluorescent protein (GFP) and nuclear localization sequence (NLS) was transiently expressed in *Nicotiana benthamiana* plants. Confocal microscopic observation revealed that the phyB-GFP-NLS formed prominent photobodies under continuous white light, but remained diffuse in darkness (Fig. 5c). In contrast, mutation of Tyr787 to Ser or Asp (Y787S or Y787D), which would disrupt the OPM parallel dimer configuration, abolished the photobody formation under the light conditions. Thus, the parallel dimer formation of phyB OPMs is essential for the photobody formation.

A similar result was also obtained with a PSM-deleted, C-terminal OPM construct of phyB (residues 625–1172) fused with GFP (phyB_OPM-GFP). Whereas the phyB_OPM-GFP localizes in the nucleus and forms photobody-like speckles as reported previously^24–26^ (Fig. 5d), both the Y787S and Y787D mutations abolished the speckle formation despite retaining nuclear localization (Fig. 5d).

## Discussion

In this study, we demonstrated that phyB autonomously forms a distinctive fibril-like multimeric structure in response to light. Cryo-EM analysis revealed that the fibril consists of the phyB-Pfr dimers as units, which are stacked into a right-handed helical structure mediated by the phyB C-terminal OPM. The double-helical architecture is mediated by extensive inter-dimer interactions primarily through HKRD. Within each phyB dimer unit, PAS1, Mod, PAS2, and HKRD form parallel dimers, and their arrangements are substantially different from those observed in PhyB-Pr. In particular, two Mod helices form a helix bundle, which bundles the two tandem arrays of PAS1-Mod-PAS2 in parallel. The PSM dimer is directly connected to the PAS1 dimer, forming an overall “head-to-head” dimer (Fig. 6a). Thus, the current structures provide the full architecture of active phyB-Pfr and the principles of multimerization for higher-order organization (Fig. 6). As the absorption spectra reached a plateau before significant accumulation of the fibril-like multimers (Supplementary Fig. 1-3 and Fig. 1e), the phyB-Pfr dimer gradually accumulates into multimers after photoconversion. The OPM structure of the free phyB-Pfr dimer was not resolved in the current structures and the previous studies^18,19^, probably due to its inherent flexibility.

**Figure 6.**
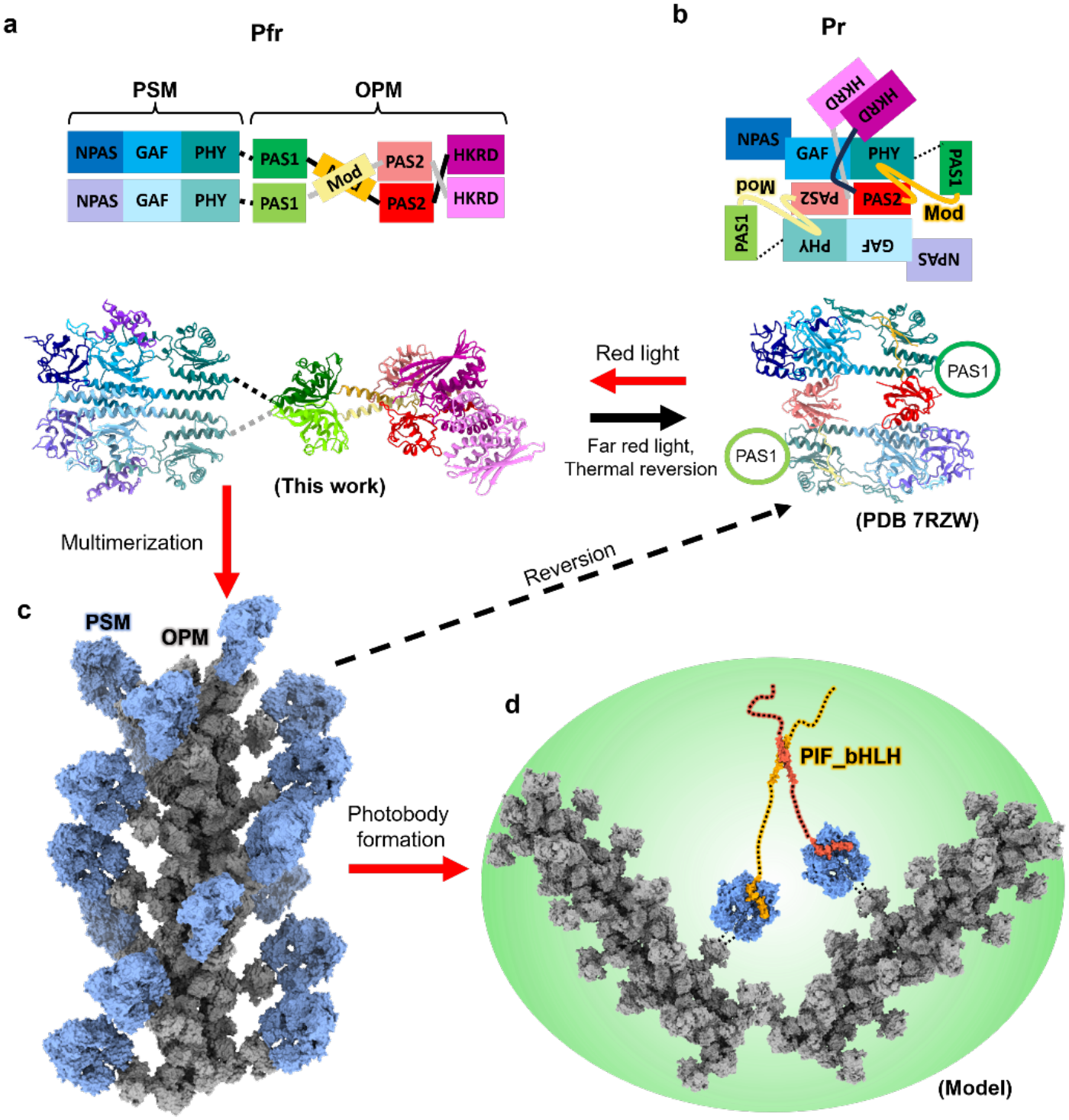
The Pr-Pfr photoconversion of phyB and higher-order structure formation. **a** The full-length phyB-Pfr structure in schematic (upper) and cartoon (lower) representations. **b** The structure of phyB-Pr in schematic (upper) and cartoon (lower) representations. In the cartoon model, HKRD is omitted for the visibility. **c** The phyB-Pfr dimers autonomously assemble into a brush-like fiber structure. The C-terminal OPM forms the fiber core, while the N-terminal PSM becomes the bristles of the brush. **d** A model of photobody formation, in which a PIF molecule, a client protein, bridges adjacent phyB fibrils. PIF is a dimeric protein, which can mediate multivalent interactions to facilitate higher-order assembly.

Based on the phyB-Pr and phyB-Pfr structures, we propose a model of photoconversion from Pr to Pfr (Fig. 6). In the Pr dimer, two PSMs are arranged in a “head–to–tail” fashion, and therefore, the PHY domain and its following PAS1 domain in one protomer are far apart from those in the other protomer. This arrangement prevents dimerization of PAS1 and Mod. Upon the red-light absorption, chromophore isomerization triggers conformational rearrangements within the PSM, yielding a parallel, “head-to-head” PSM dimer^18,19^. PIF may facilitate and stabilize this dimerization. This change disrupts the interaction between Mod and PHY, allowing transition of the Mod conformation from a β–hairpin to an α-helix and dimerization of PAS1, Mod, and PAS2. The “head–to–head” arrangement of the PSM dimer, in which the C-termini of the PHY domains come into close proximity, may also facilitate the OPM parallel dimer formation. The HKRD dimer asymmetrically packs to the PAS2 dimer to complete the Pfr form. Subsequently, the resultant phyB-Pfr dimers accumulate in a helical fashion, establishing the phyB-Pfr multimer.

The refolding of Mod from a β-hairpin structure in phyB-Pr into an α-helical bundle in phyB-Pfr is a notable feature of the structural transition during photoconversion. Previous structural studies on bacterial and plant phytochromes revealed a drastic remodeling in the PHY sensory tongue within the PSM^6,18,19,37,38^. Structural remodeling was also reported in bacterial phytochromes, including light-dependent reorganization of the neck region connecting PSM and OPM^39,40^. These observations illustrate propagation of photoactivation-induced structural changes from PSM to OPM. Previous crystallographic and biochemical studies suggested that the bacterial output domains may regulate light-dependent dimer contacts^41,42^. A recent cryo-EM study showed a tetrameric (dimer-of-dimers) assembly of bacterial phytochromes via the histidine kinase domain (HKD)^40^. HKD and HKRD may be a common platform for oligomerization/multimerization of phytochromes.

In this study, we revealed that phyB-Pfr forms a fibril-like multimeric structure through its C-terminal OPM. This is consistent with a previous observation that phyB-Pfr and the C-terminal OPM undergo oligomerization^22^. A single mutation in Mod (Y787D) impaired the fibril formation, suggesting that the conformational change in the OPM from Pr to Pfr is essential for the phyB self-assembly. This provides a mechanistic framework for how photoactivation of phyB triggers higher-order assembly.

The activated phyB-Pfr translocates from the cytoplasm to the nucleus, where it forms photobodies. The photobody formation highly depends on the C-terminal OPM of phyB^24–26^. PhyB-Pfr and phyB^YH^ form liquid-like droplets even in human cells^22^. These observations have led to a proposal that phyB itself undergoes condensation through its OPM and serves as a scaffold for the photobody formation^22^. In this study, we revealed that the Mod mutations (Y787D/S), which would disrupt the OPM parallel dimer configuration, abolish both the light-dependent photobody formation of phyB and the photobody-like speckle formation of the C-terminal OPM. In addition, a few phyB mutations previously shown to impair photobody formation, including G767R, and E812K, are located within the interface of the PAS1-Mod-PAS2 parallel dimer^9,24^. These observations support the importance of the PAS1-Mod-PAS2 region within the OPM in the phyB photoconversion, higher-order assembly, and photobody formation.

Since there is apparent correlation between the light-dependent phyB multimerization and photobody formation, we propose a model that the multimeric structures of phyB-Pfr may underlie the photobody formation (Fig. 6). In the photobodies, various client proteins, including PIFs, associate with phyB to mediate multivalent interactions^20^. As shown in the phyB-Pfr/PIF6N structure, one PIF molecule binds to the dimeric PSM protruded from the phyB-Pfr multimer. Through the PIF/PSM interaction, a PIF dimer could bridge adjacent phyB-Pfr multimers, thereby contributing to photobody formation (Fig. 6d). Conversely, upon the absorption of far-red light or through thermal reversion, Pfr reverts to Pr, leading to decomposition of photobodies^31,32^. The observed multimeric structure of phyB-Pfr is incompatible with phyB-Pr due to severe steric conflict (Supplementary Fig. 13f). Therefore, when reverted to the Pr state, phyB-Pr may inevitably dissociate from the fibril-like multimers, leading to the size reduction or decomposition of photobodies. Thus, our model provides a plausible structural explanation for the light-driven assembly and disassembly of phyB higher-order structures. Future studies, such as super-resolution imaging and cryo-electron tomography, would clarify these mechanisms.

## Methods

### Protein Expression and Purification

The ORFs for *Arabidopsis thaliana* phytochrome B wild type, the constitutively active Y276H mutant (phyB^YH^), and the Y276H/Y787D double mutant (phyB^YH/Y787D^) were cloned into pETDuet–1 (Novagen) with an N–terminal His tag followed by an HRV 3C cleavage site. Heme oxygenase (HO1) and phytochromobilin:ferredoxin oxidoreductase (HY2) were cloned into pCDF^24,34^. PhyB proteins were co–expressed with HY2 and HO1 in *Escherichia coli* KRX harboring the pMINOR plasmid^43^. Cell pellets were resuspended in lysis buffer (20 mM Tris–HCl pH 8.0, 500 mM NaCl, 20 mM imidazole, 0.1 mM PMSF, 1 mM benzamidine), disrupted by sonication, and clarified by centrifugation (25,000 × g, 30 minutes, 4 °C). The supernatant was applied to a Ni affinity column (Ni–Sepharose 6 FF, Cytiva). After sequential washes with 20 mM and 40 mM imidazole buffers, the His tag was removed by on–column HRV 3C protease cleavage for 16 hours at 4 °C. The flow–through was diluted to 150 mM NaCl and further purified by anion–exchange chromatography (Resource Q, 1 mL, Cytiva), followed by size–exclusion chromatography (HiLoad 16/60 Superdex 200, Cytiva) equilibrated in 20 mM HEPES–NaOH pH 8.0, 150 mM NaCl, 1 mM DTT. Purified phyB, phyB^YH^ and phyB^YH/Y787D^ were concentrated to 8.3, 3.5, and 5.0 mg/mL, respectively, by ultrafiltration (Amicon Ultra, 50 kDa MWCO; Merck).

The gene encoding the N-terminal fragment of PIF6 (PIF6N; residues 1-141) was cloned into pETDuet-1 with the N-terminal His and FLAG tags. The protein was expressed in *E. coli* Rosetta2(DE3). Cell pellets were resuspended in lysis buffer (20 mM Tris-HCl pH 8.0, 500 mM NaCl, 0.1 mM PMSF, 1 mM benzamidine), disrupted by sonication, and clarified by centrifugation. The supernatant was purified by Ni affinity chromatography (Ni-Sepharose 6 FF, Cytiva), followed by anti-FLAG affinity chromatography using FLAG-M2 agarose (Sigma). FLAG-eluted fractions were exchanged into a buffer composed of 20 mM HEPES-NaOH pH 7.5, 150 mM NaCl, 0.1 mM EDTA, and concentrated to 1.35 mg/mL by ultrafiltration.

### Zinc fluorescence assay

Protein samples were separated by SDS-PAGE. Following electrophoresis, the gel was incubated in a zinc acetate solution (150 mM Tris–HCl pH 7.0, 20 mM zinc acetate), and fluorescence was detected using a Typhoon imager (Cytiva) with the Cy5 channel. After fluorescence imaging, the same gel was stained with Coomassie Brilliant Blue (CBB) to visualize total protein levels. Apo-phyB expressed without HO1 and HY2 was used as a negative control.

### Absorption spectra measurement

PhyB samples were diluted to 1.3 mg/mL in a buffer containing 20 mM HEPES-NaOH (pH 8.0), 150 mM NaCl, and 1 mM DTT, and incubated either in darkness or under continuous illumination with white light from fluorescent tubes (2.7 μmol m⁻² s⁻¹) or red light from light-emitting diodes with emission maxima at 633 nm (2.3 μmol m⁻² s⁻¹). Absorption spectra were recorded on a NanoDrop One spectrophotometer (Thermo Fisher Scientific).

### Cryo-EM Sample Preparation and Grid Vitrification

For wild-type phyB, samples were vitrified immediately after purification or after incubation at 4 °C for 1, 2, or 5 days under either dark or light conditions. For the incubation experiments, phyB was diluted to 2.1 mg/mL. In the light conditions, samples were incubated under continuous white light from fluorescent tubes (2.7 μmol m⁻² s⁻¹). For the phyB/PIF6 complex samples, PIF6N was added to phyB at a molar ratio of 2:1 and incubated under light conditions for two days. PhyB^YH^ and phyB^YH/Y787D^ were adjusted to 3.5 mg/mL and incubated in the dark at 4 °C for five days. Following incubation, phyB^YH^ was diluted to 1.6 mg/mL and crosslinked with 0.3 mM BS3 (bis[sulfosuccinimidyl] suberate) for 30 minutes at 4 °C. The reaction was quenched by adding Tris–HCl pH 7.5 to a final concentration of 100 mM. Immediately before vitrification, Tween-20 was added to all samples to a final concentration of 0.007%, and samples were adjusted to a final phyB concentration of 1.3 mg/mL. 2.5 μL of sample was applied to Quantifoil R1.2/1.3 Au 300–mesh grids (Quantifoil Micro Tools). Grids were plunge–frozen using a Leica EM GP2 at 10 °C and 75% relative humidity.

### Cryo–EM Data Collection

Grids were imaged on a Krios G4 transmission electron microscope (Thermo Fisher Scientific) equipped with a BioQuantum energy filter and a K3 direct electron detector (Gatan). Data were collected at a calibrated pixel size of 0.83 Å/pixel (nominal magnification 105,000×) as 48–frame movies with an exposure time of 2.6 seconds per movie and a total dose of 51–56 e⁻/Å². The data collection details and image processing statistics for each dataset are listed in Table S1. Movies were aligned and dose–weighted using RELION 3^44^, and CTF parameters were estimated with CTFFIND^45^.

### Single particle analysis of phyB^YH^ fibril-like multimer

Particles were picked using Topaz^46^ and Warp^47^. The Topaz network was trained on coordinates of phyB oligomers obtained from preliminary analysis. For dataset 2, which contains 20,231 micrographs, the particles were divided into three subsets in order to reduce computation time, and were merged after 2D and 3D classifications. Particles were extracted with a box size of 265.6 Å at 1.66 Å per pixel, followed by 2D classification in RELION 3. Particles showing clear fibrous features were used to generate an initial 3D model using cryoSPARC^48^. This initial 3D model was used as a reference for 3D classification with blush regularization in RELION 5^49^. Approximate 920,000 particles with well-defined fiber core (HKRD and PAS2 regions) were selected for subsequent 3D refinement, local CTF estimation, beam–tilt refinement, and Bayesian polishing. Helical parameters were estimated from the map, and were applied for further 3D classification (tube diameter = 180 Å; helical rise = 26–30 Å; twist = 128–136°; number of asymmetric units = 4; central Z length = 30%). The refined helical rise and twist were 28.2 Å and 132°, respectively. Particles with good PAS1 density were re–extracted with box size of 265.6 Å at 1.328 Å per pixel, and the particles from two datasets were merged. The particles were further classified with blush regularization and applying fixed helical parameters (tube diameter = 220 Å; helical rise = 28.2 Å; twist = 132°; asymmetric units = 7; central Z length = 30%). 516,576 particles were selected for final 3D refinement under helical symmetry (tube diameter = 220 Å; helical rise = 27–29 Å; twist = 131–133°; asymmetric units = 7; central Z length = 30%) yielding a map at 3.0 Å resolution (Supplementary Fig. 8).

### Single-particle analysis of wild-type phyB datasets

Particles were picked using Topaz employing the default ResNet16 model and two models trained on representative Pr-state dimer and Pfr-OPM fibril particles. Following 2D classification, particles assigned to the Pr-state dimers or Pfr-fibrils were merged, and duplicate particles were removed. Separate 3D classification workflows were then performed for the Pr-dimeric and Pfr-fibrous particle populations. After 3D refinement, CTF refinement, and Bayesian polishing, the Pr-state dimers were subjected to a second round of 3D classification with local angular searches, while the Pfr-fibril particles were classified and refined under helical symmetry using parameters derived from the phyB^YH^ fibril reconstruction. Final reconstructions were obtained from 163,967 particles for freshly-purified (0-day) Pr-state dimer (3.6 Å), 267,175 particles for the 5-day dark-incubated Pr-state dimer (3.3 Å), 155,469 particles for the light-incubated Pfr-OPM fibril (3.1 Å), and 501,008 particles for the Pfr-OPM fibril formed in the presence of PIF6N (2.9 Å) (Table S2 and Supplementary Fig. 4-6 and 10).

To identify particles corresponding to the PIF6N-associated Pfr-PSM dimer (PSM/PIF6N), 1,008 particles adjacent to the OPM fibrils were manually picked from 67 micrographs and used to train a Topaz model. The trained model was applied to the entire dataset, followed by 2D classification. Particles exhibiting the PSM-dimer features were used for a second round of Topaz training and for reference-based 2D template matching. Template matching was performed to increase particle numbers and to reduce potential bias arising from the initial assumption that the PSM particles were preferentially located near the OPM fibrils. Several rounds of 3D classification, Bayesian polishing, CTF refinement, and an additional round of Topaz training were performed. Owing to the pseudo two-fold symmetry of the PSM dimer, relax C2 symmetry was applied in the later stages of 3D classification and in the final 3D refinement. A final reconstruction of the PSM/PIF6N complex was obtained from 92,671 particles at 3.7 Å resolution (Supplementary Fig. 11).

### Model building

For the OPM fibril structure, the HKRD and PAS2 domains of Pr–state phyB (PDB 7RZW) were fitted into the maps, and regions exhibiting conformational changes were rebuilt using WinCoot^50^ and ISOLDE^51^. Models for Mod and PAS1 regions were generated with AlphaFold3^52^, and fitted to the corresponding density. Final real–space refinement was performed using Phenix^53^.

For the Pr-state dimer structure, the previously reported phyB-Pr structure (PDB 7RZW) was fitted into the cryo-EM map and refined by real-space refinement in Phenix.

For the PSM/PIF6N complex structure, the previously reported phyB-PIF6 complex structure (PDB 8YB4) was fitted into the cryo-EM map and refined using Phenix. As the N-terminal extension of phyB was resolved in the chain A of our current structure, the coordinates of this part were built by transferring the corresponding region from the chain B of PDB 8YB4.

### Photobody formation analysis

For the expression of phyB (and its variants) in plants, we employed the previously described pPZP211/35S-PBG-nosT and pPZP211/35S-CG-nosT vectors^24^, which express full-length phyB fused C-terminally to sGFP and the phyB C-terminal domain (residues 625–1172) fused C-terminally to sGFP (phyB_OPM-GFP), respectively, under the control of CaMV 35S promoter. An NLS was added downstream of sGFP in the pPZP211/35S-PBG-nosT vector^24^ to express phyB-GFP-NLS. Mod helix bundle mutations were then introduced by site-directed mutagenesis into this vector and the pPZP211/35S-CG-nosT vector. The resulting constructs were introduced into *Agrobacterium tumefaciens* strain GV3101 and infiltrated into leaves of 6-week-old *Nicotiana benthamiana* plants. After infiltration, plants were incubated at 22 °C under continuous white light or darkness for phyB-GFP-NLS (Fig. 5c) and under continuous white light for phyB_OPM-GFP (Fig. 5d). GFP fluorescence was imaged 1.5–2 days after infiltration using a laser-scanning confocal microscope (LSM 780; Carl Zeiss) with 488-nm excitation and a 493– 598-nm emission window.

## Data availability

The cryo-EM maps and coordinates have been deposited in the Protein Data Bank (PDB) and Electron Microscopy Data Bank (EMDB), respectively, with accession codes: phyB^YH^ OPM fiber (PDB 22AC, EMD-68130), wild-type phyB dark-incubated Pr-state dimer (PDB 45DW, EMD-83204), wild-type phyB light-induced OPM fiber (PDB 45EU, EMD-83220), wild-type phyB–PIF6 OPM fiber (PDB 45ED, EMD-83208), and the phyB–PIF6 photosensory module complex (PDB 45ET, EMD-83219).

## Acknowledgments

The cryo-EM experiments were performed with the Krios G4 microscope at the RIKEN Yokohama Cryo-EM Facility (R-COMS_IMS). This work was supported by the Japan Society for the Promotion of Science KAKENHI (grant numbers JP20H05906 (to T.M. and S.S.), JP20H05690 and JP24H00062 (to S.S.), JP20H05905, JP25H01345, and JP25H00992 (to T.M.), and JP23KJ1163 (to Y.K.)).

## Author contributions

Y.M., Y,O, T.M., and S.S. designed this study. Y.M., K.H., Y.K., M.G, and M.A. performed experiments. Y.M., K.H., Y,K, T.M., and S.S. wrote the manuscript. All the authors discussed the results and commented on the manuscript.

## Supplementary Information for

**Supplementary Figure 1.**
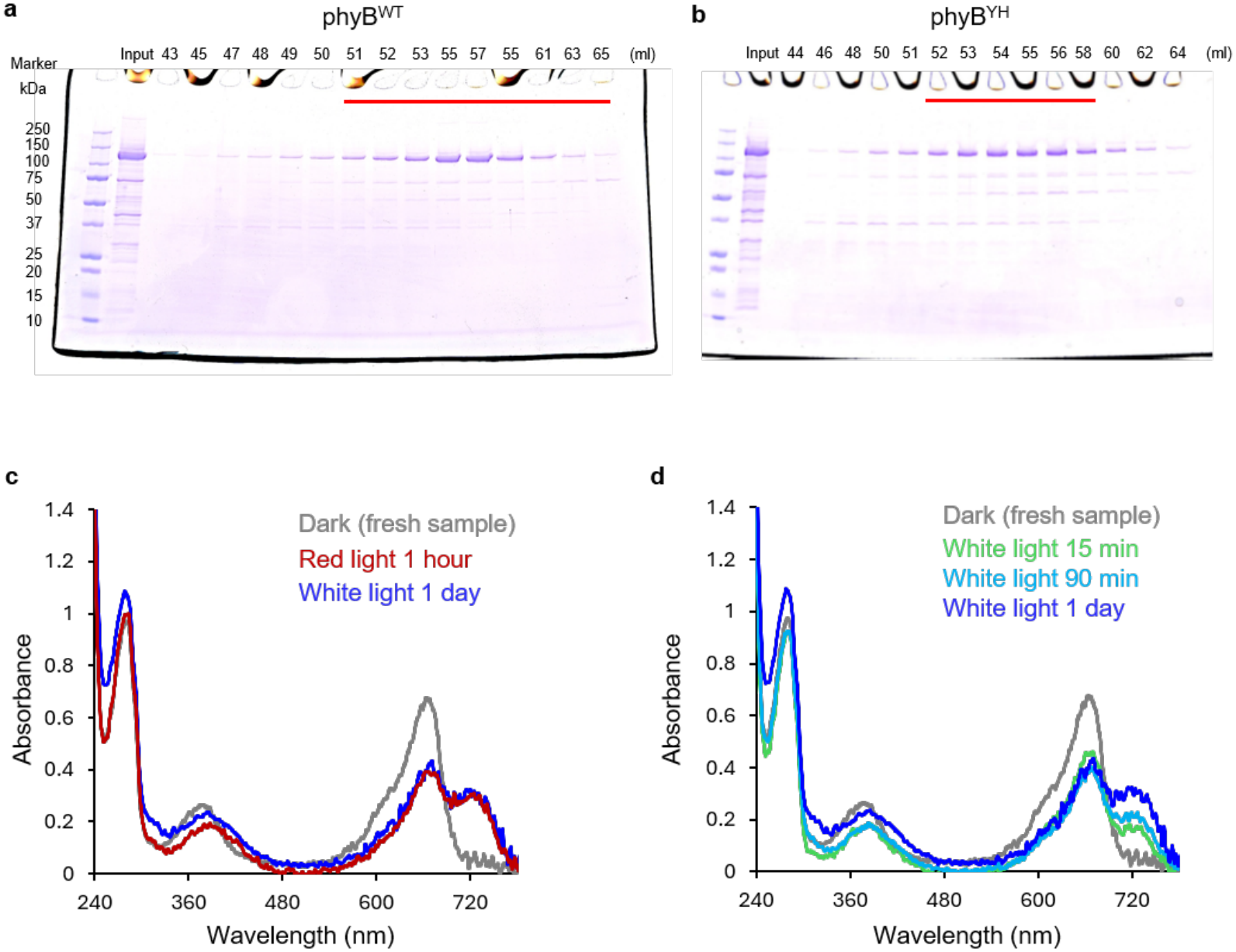
Purification of phyB proteins and photoconversion. **a,b** SDS–PAGE analysis of fractions from size-exclusion chromatography purification of wild-type phyB (a) and phyB^YH^ (b). Fractions used for cryo-EM sample preparation are indicated. **c,d** UV-vis absorption spectra evaluating the photoconversion of wild-type phyB. Each spectrum represents the average of three repeated measurements from the same sample. Note that the spectra for the fresh sample (0 day) and the 1-day white-light incubated sample are the same between panels c and d.

**Supplementary Fig. 2.**
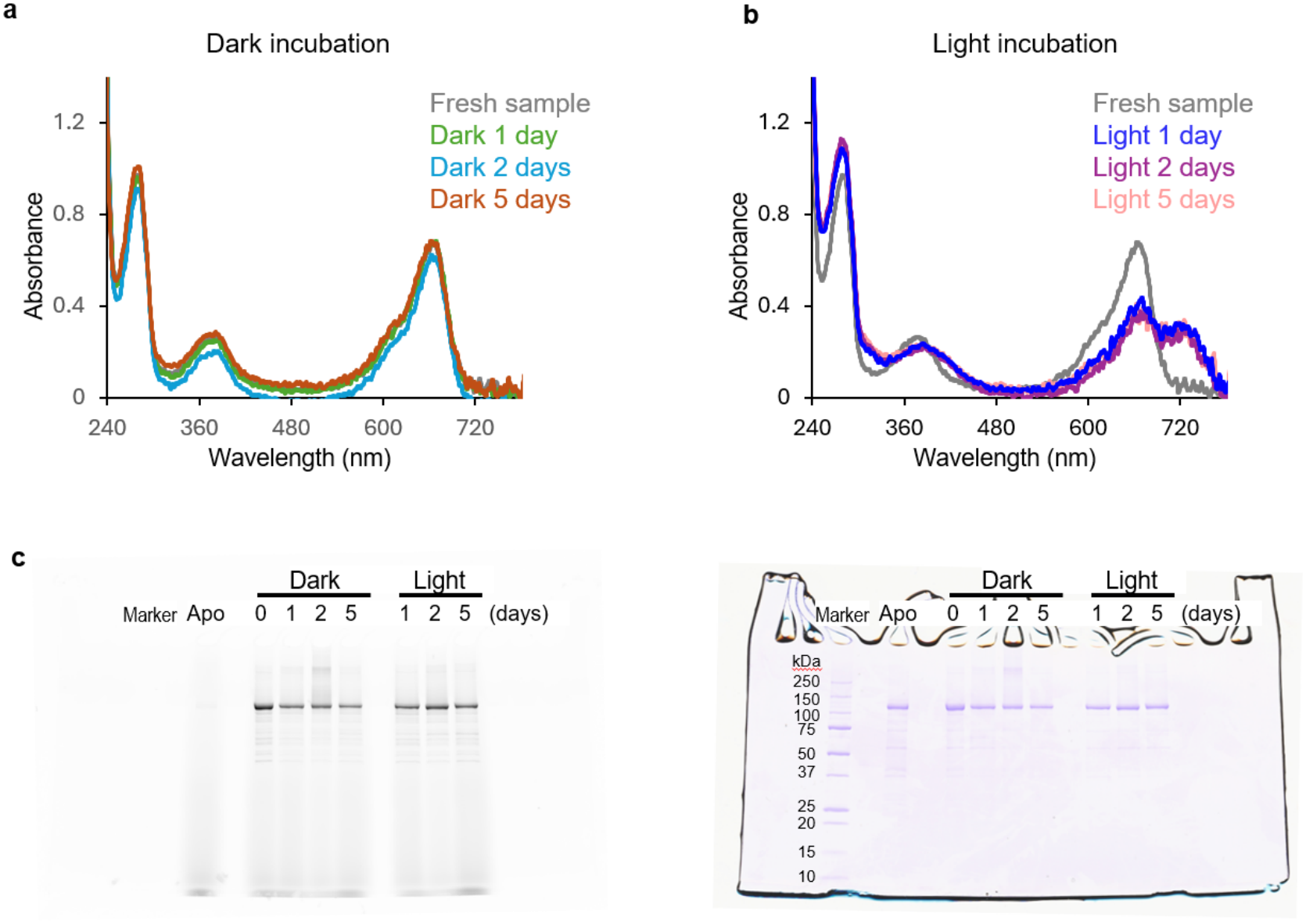
Time course of absorption spectra and chromophore retention obtained under darkness or white-light illumination. **a, b** Time course of absorption spectra obtained under darkness (a) or white-light illumination (b). Each spectrum represents the average of three repeated measurements from the same sample. Note that the spectrum for the fresh sample (0 day) is the same between panels a and b. **c** Zinc-fluorescence assay evaluating covalent chromophore attachment during incubation. PhyB samples were separated by SDS-PAGE. The gel was subjected to in-gel zinc fluorescence detection using the Cy5 channel (left), followed by Coomassie Brilliant Blue (CBB) staining to visualize total protein (right).

**Supplementary Fig. 3.**
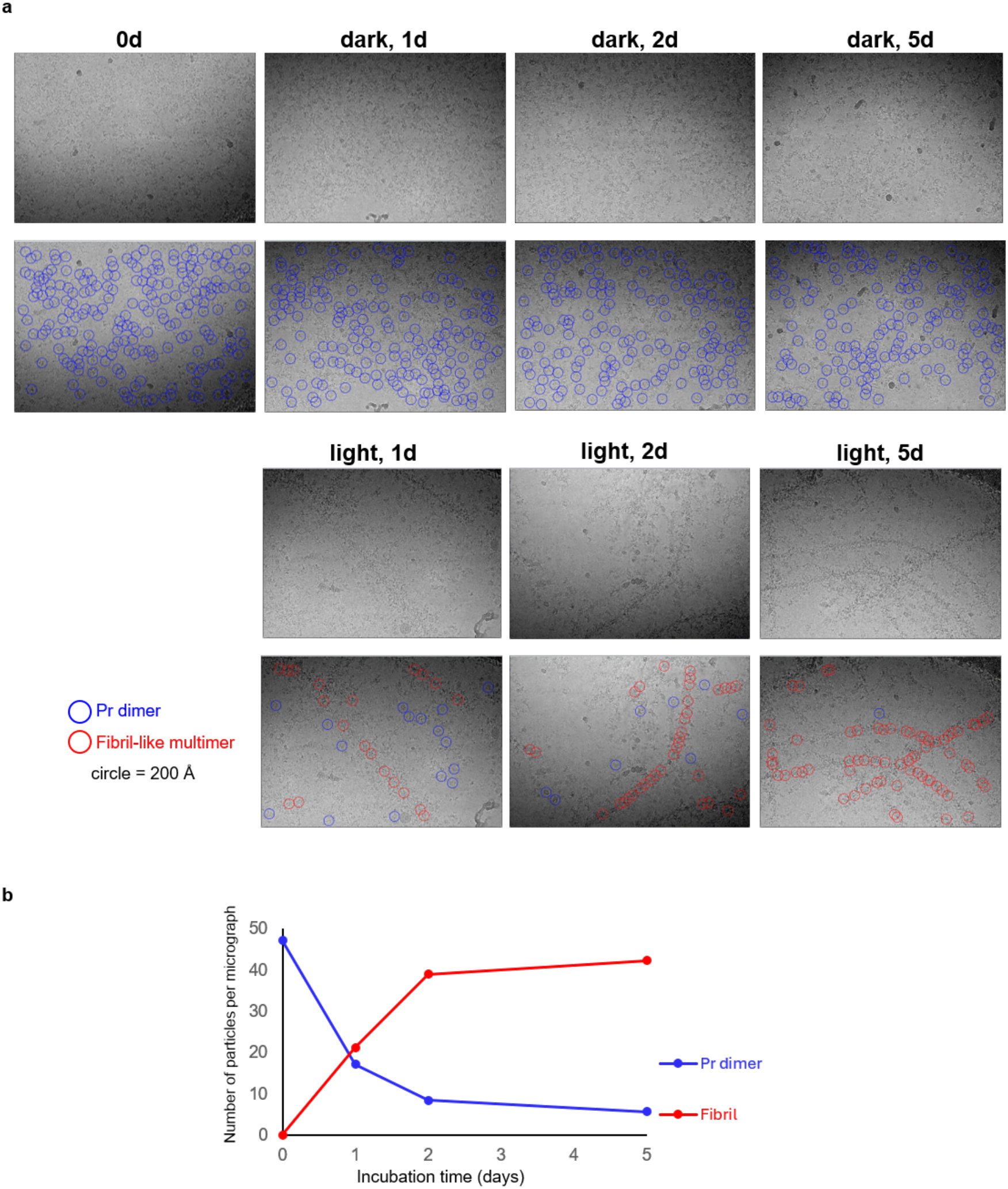
Time-course cryo-EM micrographs of wild-type phyB under light and dark incubation conditions. **a** Representative cryo-EM micrographs of wild-type phyB immediately after purification (day 0) and after incubation at 4 °C under light or dark conditions for 1, 2 or 5 days. For each conditions, the Topaz-denoised micrograph is shown together with the corresponding image overlaid with particle positions. Blue and red circles indicate particles classified as the Pr-state dimers and fibril-like multimers (Pfr), respectively. **b** Average numbers of particles assigned to the Pr-state dimers and Pfr-fibril-like multimers per micrograph during light incubation. Particle populations were estimated from the initial round of 3D classification. Note that each particle in the Pfr-fibril-like multimers comprises multiple Pfr dimers.

**Supplementary Figure 4.**
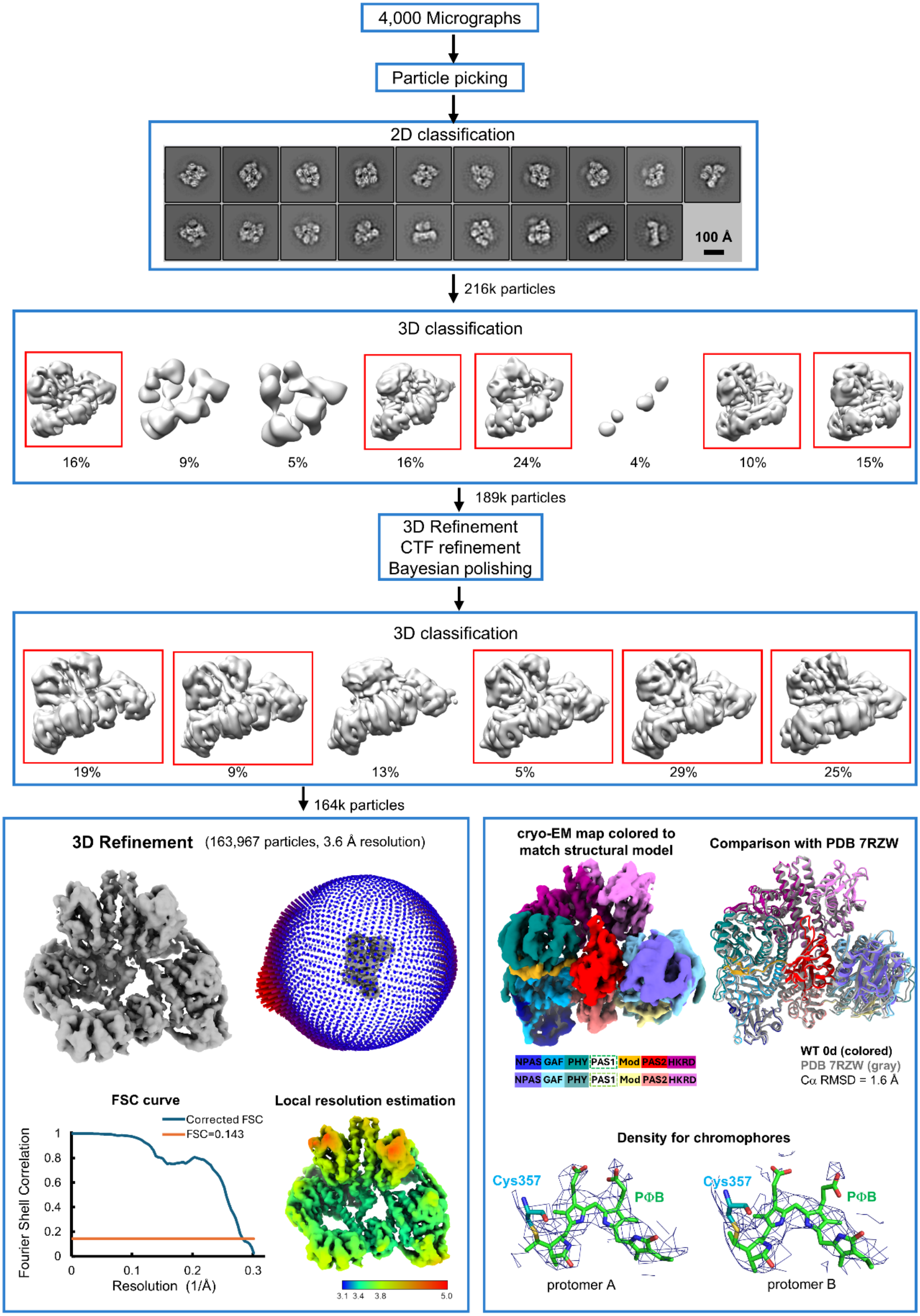
Cryo-EM analysis of freshly purified wild-type phyB (Pr).

**Supplementary Fig. 5.**
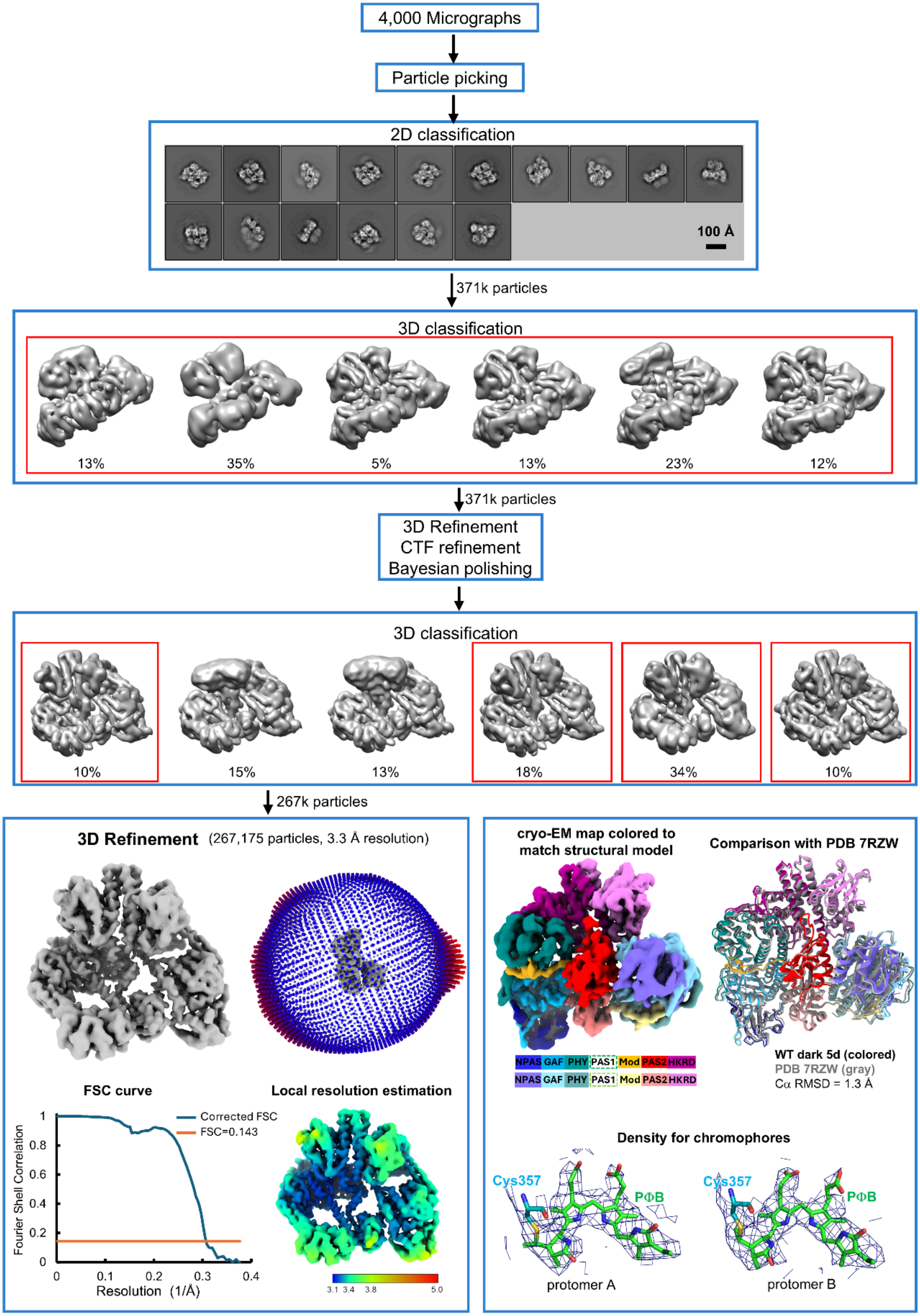
Cryo-EM analysis of dark-incubated wild-type phyB (5 days incubation).

**Supplementary Fig. 6.**
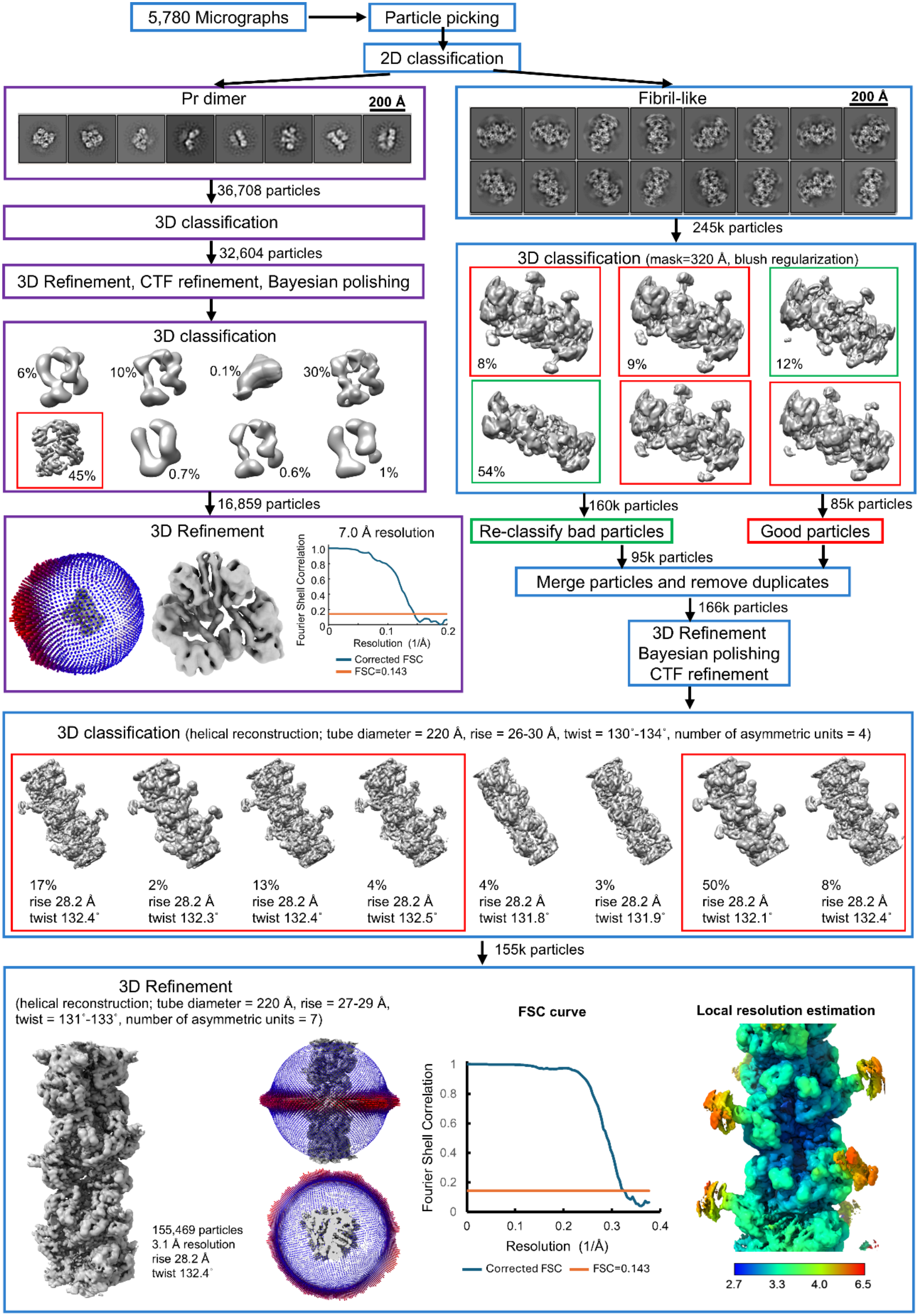
Cryo-EM analysis of the light-induced wild-type phyB fibril-like multimer (5 days incubation).

**Supplementary Figure 7.**
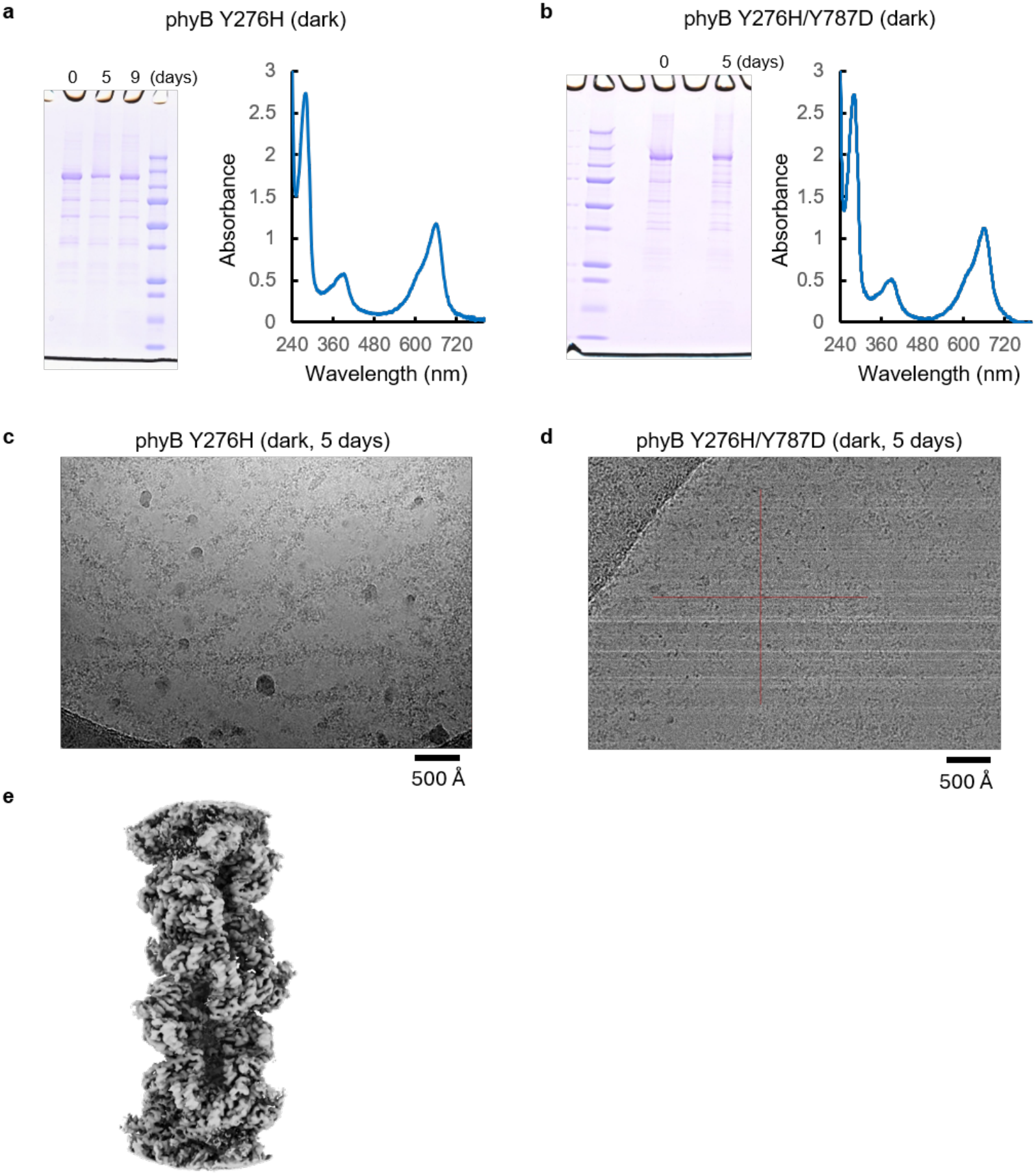
Characterization of the constitutively active phyB^YH^ mutant and the phyB^YH/Y787D^ double mutant. **a** SDS-PAGE analysis and UV-visible absorption spectrum of phyB^YH^. **b** SDS-PAGE analysis and UV-visible absorption spectrum of phyB^YH/Y787D^. **c** Representative cryo-EM micrograph of phyB^YH^ following 5 days of dark incubation. **d** Representative cryo-EM micrograph of phyB^YH/Y787D^ following 5 days of dark incubation. **e** Cryo-EM density map of the phyB^YH^ fibril reconstructed at 3.0 Å resolution (See Supplementary Fig. 7).

**Supplementary Figure 8.**
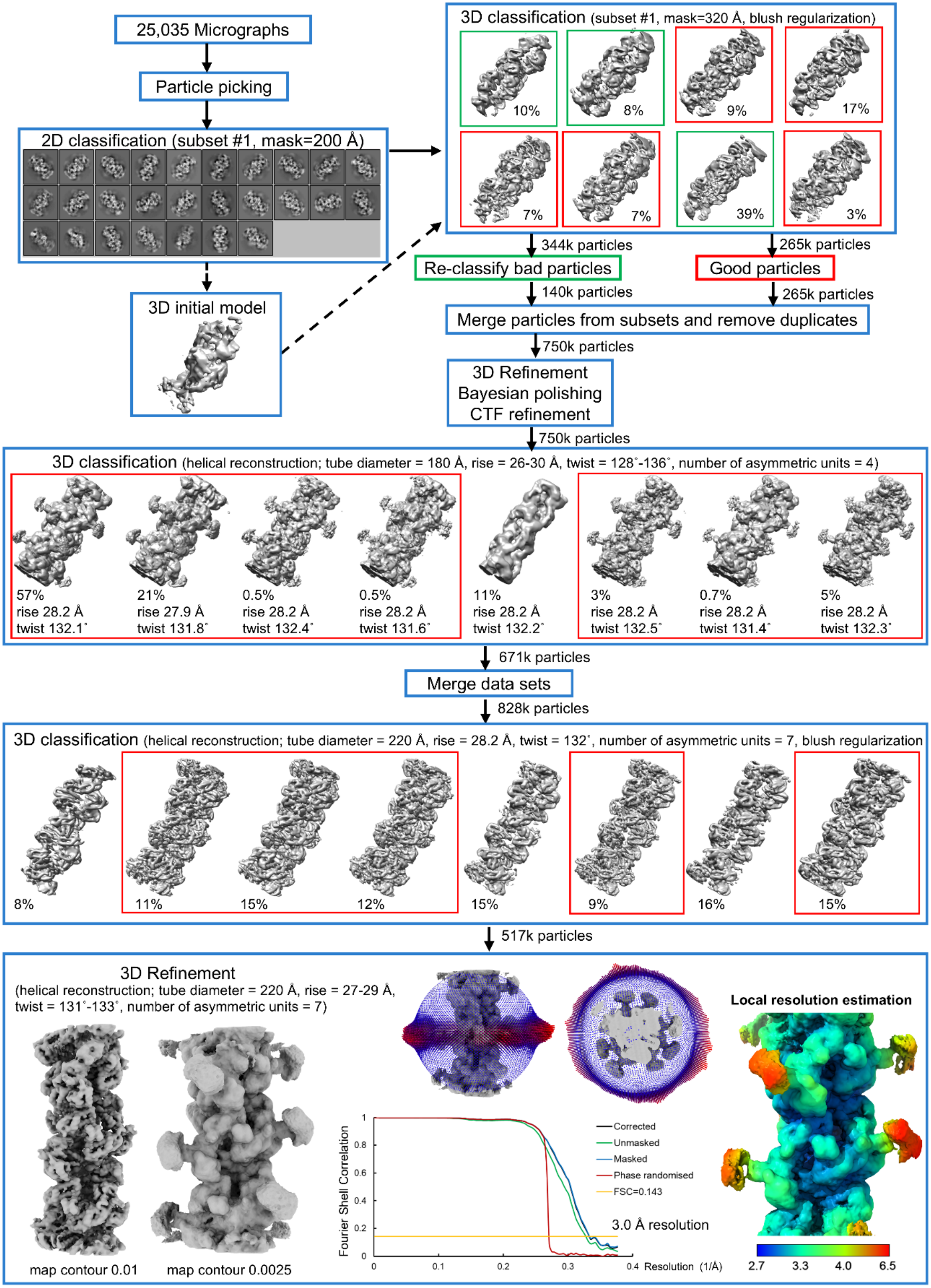
Cryo-EM analysis of the phyB^YH^ fibril.

**Supplementary Figure 9.**
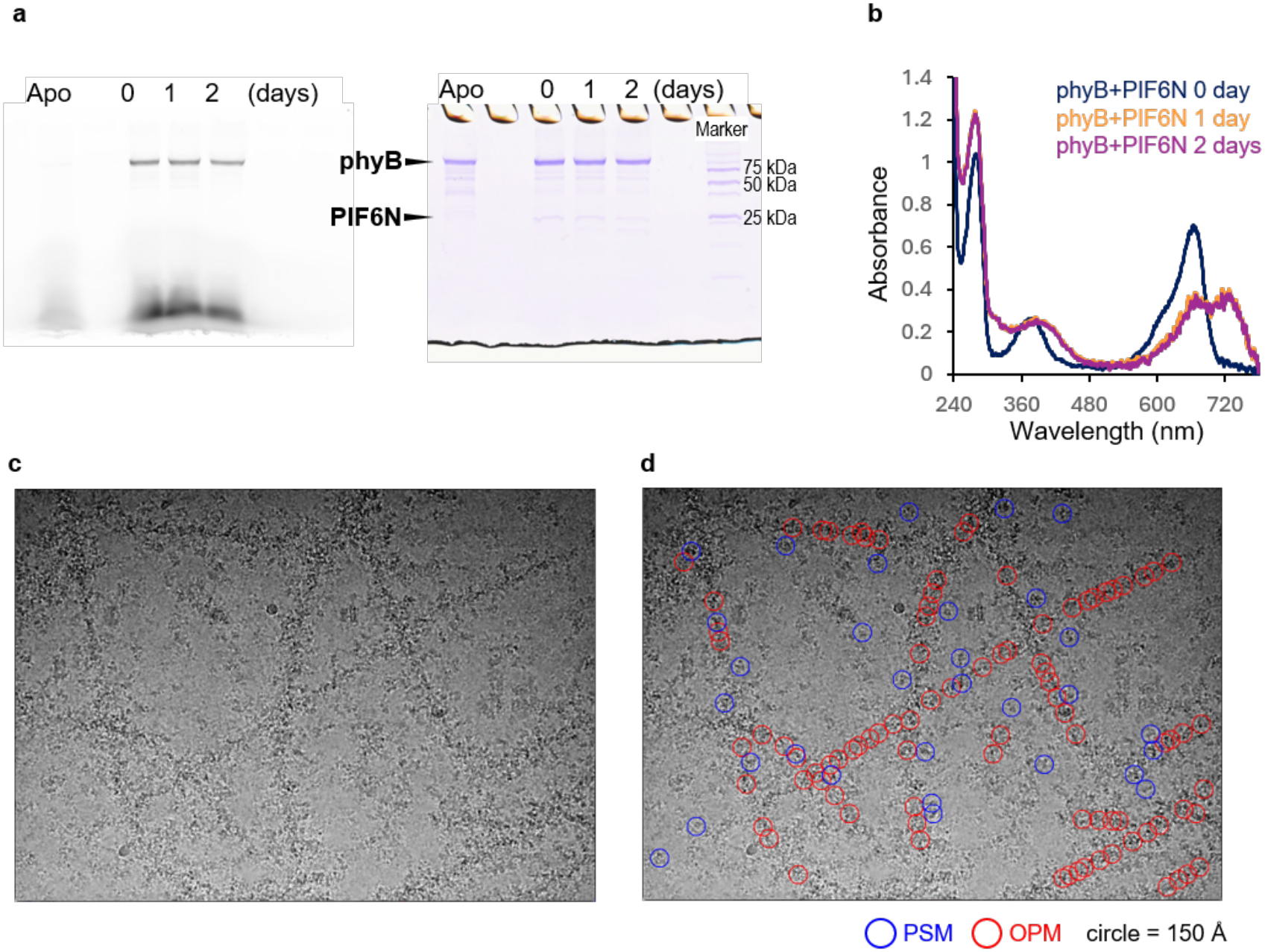
Characterization of the phyB-PIF6N sample. **a** Zinc-fluorescence assay for wild-type phyB incubated with PIF6N under light conditions. PhyB-PIF6N samples were separated by SDS-PAGE. The gel was subjected to in-gel zinc fluorescence detection using the Cy5 channel (left), followed by Coomassie Brilliant Blue (CBB) staining to visualize total protein (right). **b** Time course of UV-visible absorption spectra of wild-type phyB incubated with PIF6N under white-light conditions for 0, 1, and 2 days. Each spectrum represents the average of three repeated measurements from the same sample. **c** Representative Topaz-denoised cryo-EM micrograph of the phyB-PIF6N sample. **d** The same micrograph with representative particle locations overlaid. Red circles indicate fibrillar particles used for helical reconstruction, while blue circles indicate particles corresponding to the PSM/PIF6N complex.

**Supplementary Figure 10.**
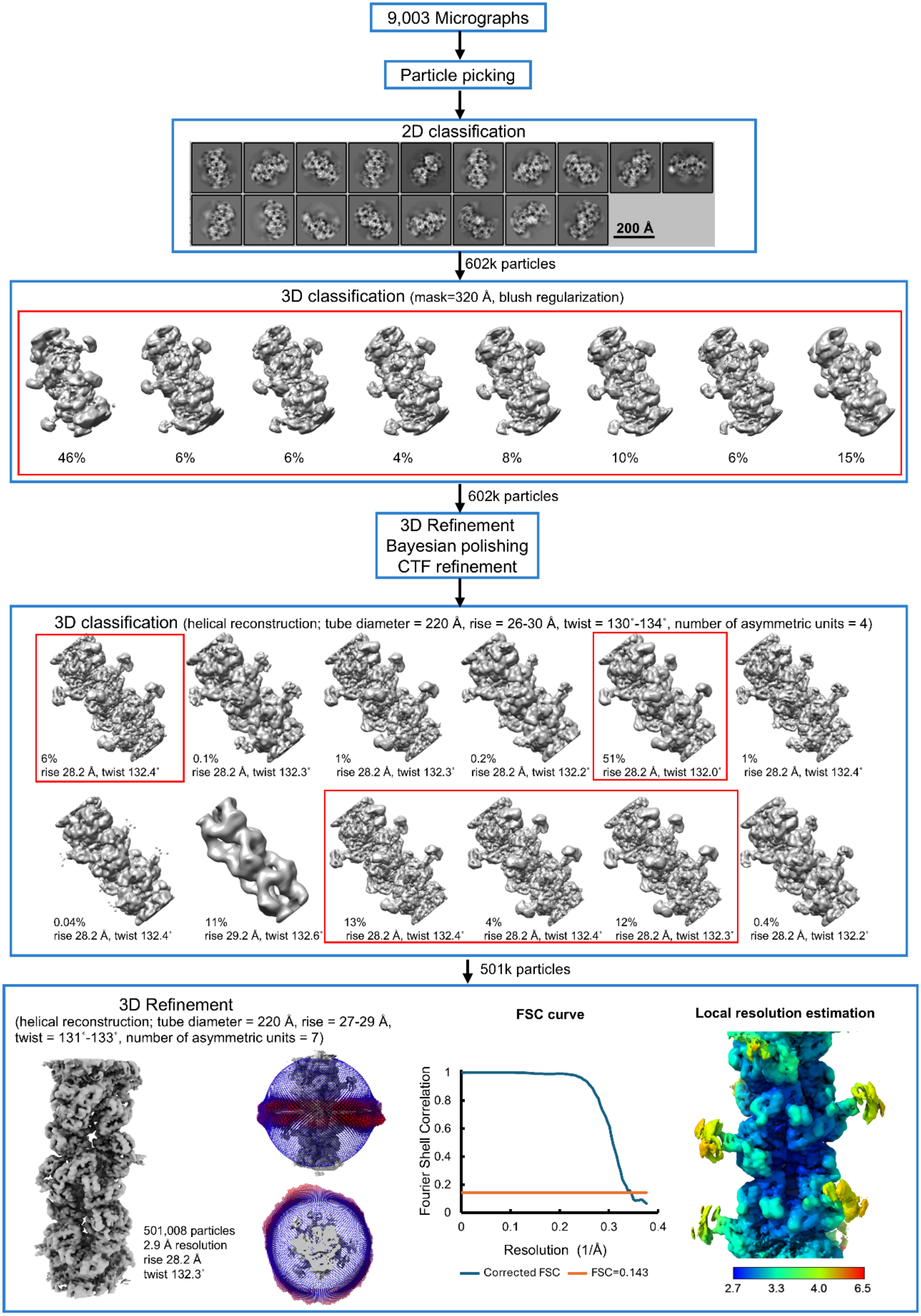
Cryo-EM analysis of the phyB OPM fibril formed in the presence of PIF6N under light conditions.

**Supplementary Figure 11.**
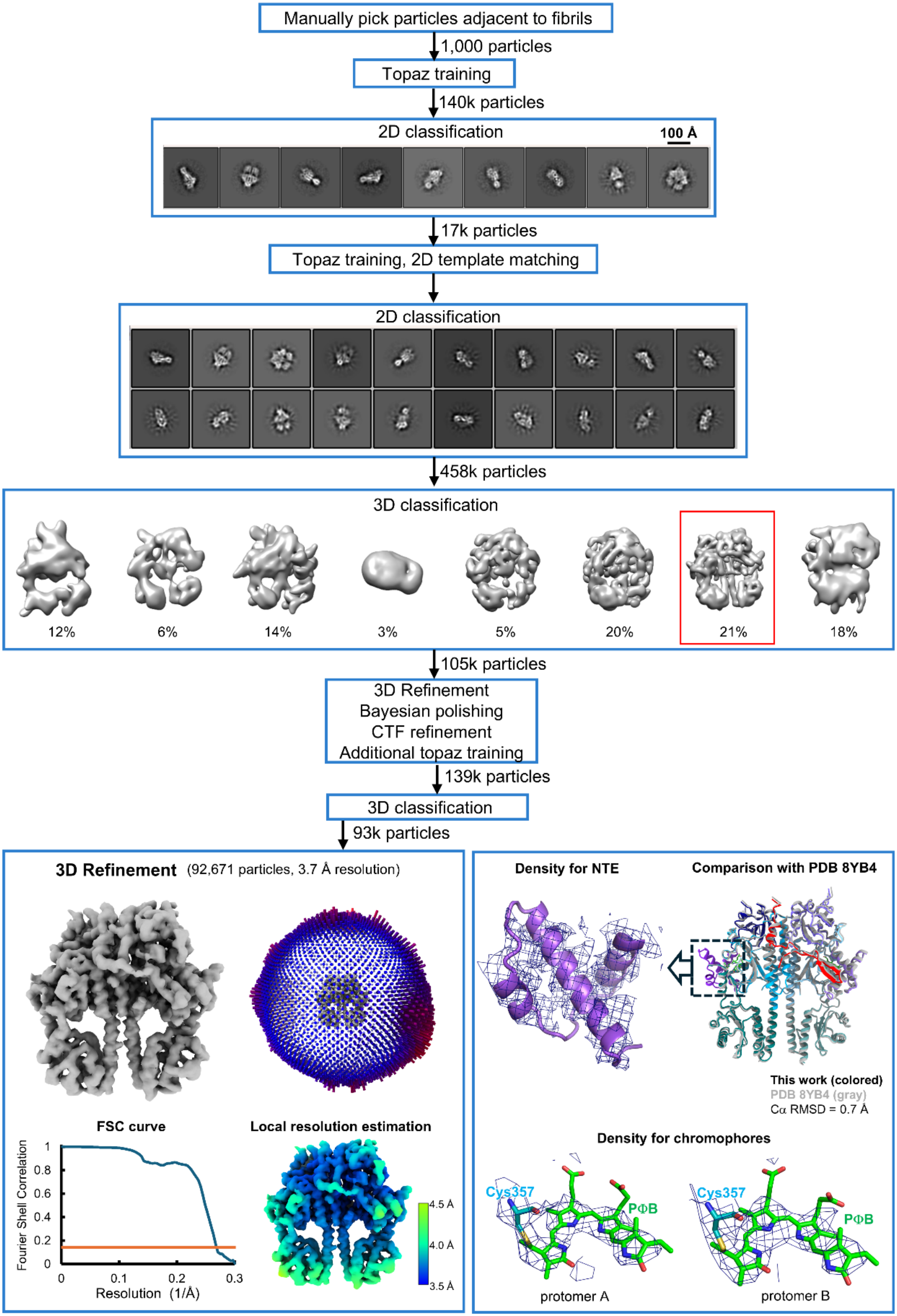
Cryo-EM analysis of the PSM/PIF6N complex formed under light conditions.

**Supplementary Figure 12.**
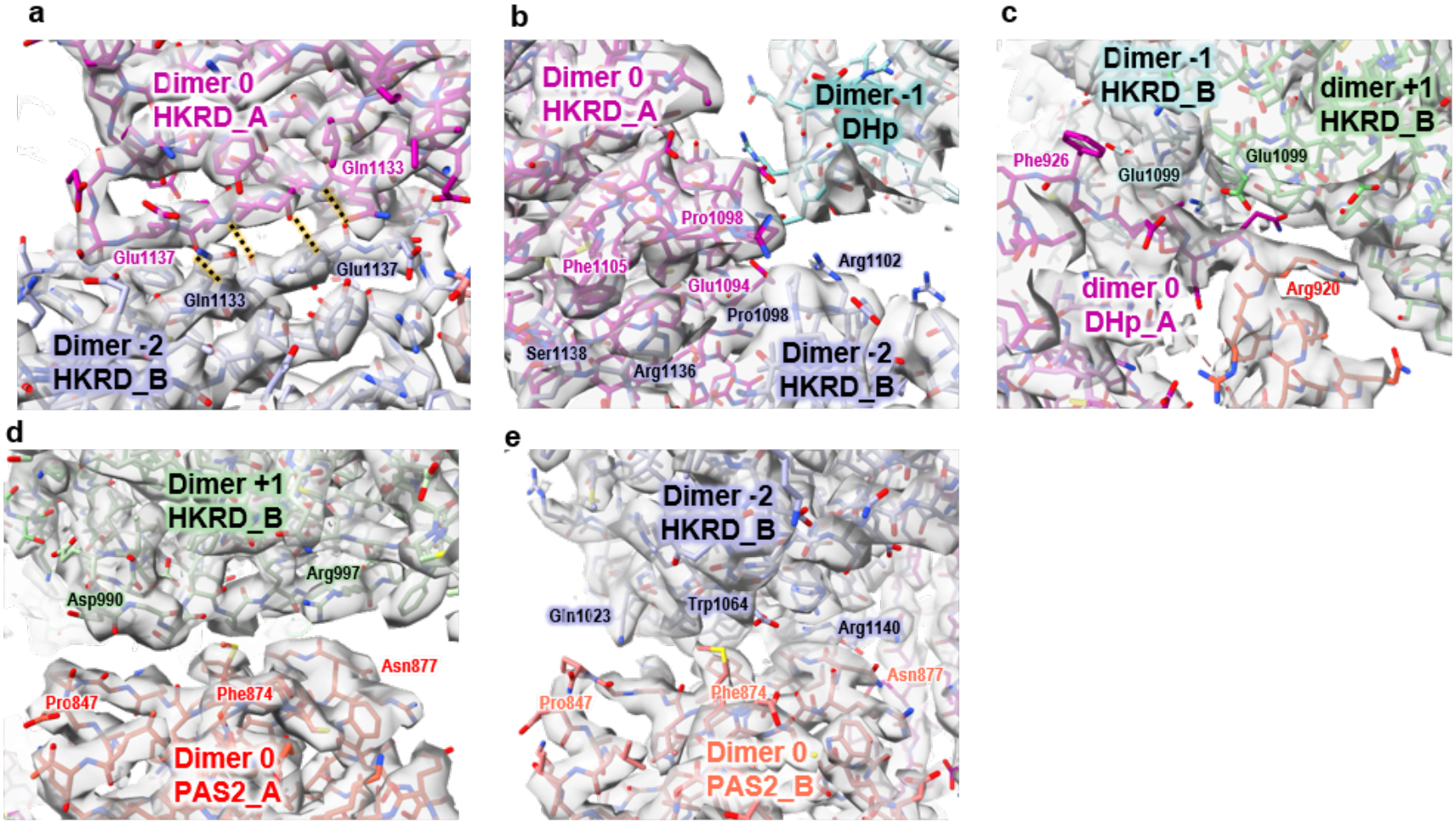
Inter–dimer contacts in the phyB-Pfr multimer. a – **e** Structural models from Figure 3c–g overlaid with semi–transparent EM density.

**Supplementary Figure 13.**
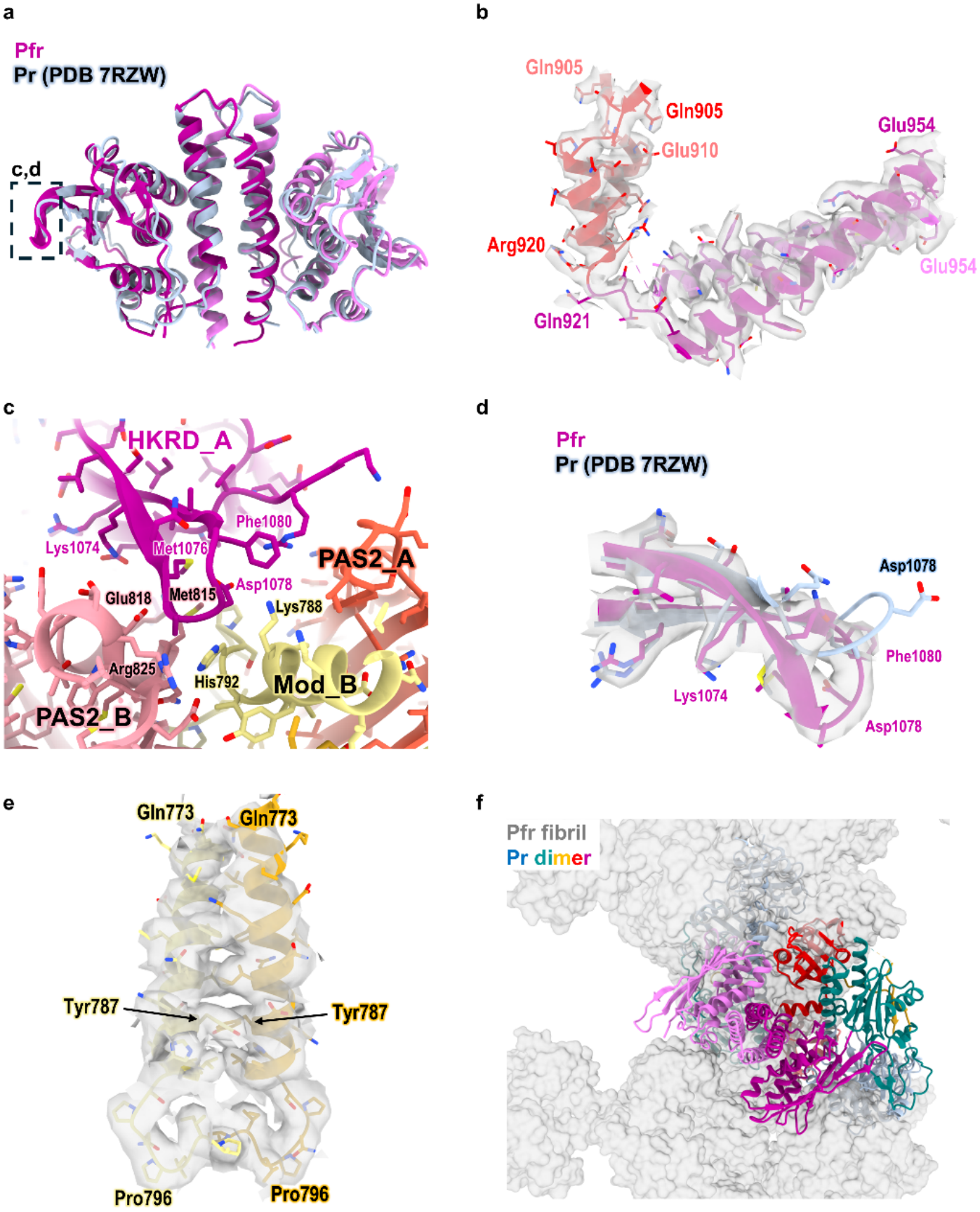
Structure of the phyB-Pfr dimer and comparison with the Pr dimer. **a** The HKRD domains from the Pr dimer (PDB 7RZW) were superimposed onto the HKRD domains of phyB-Pfr. **b** Structural model of the DHp α1 region overlayed with a semi-transparent EM density map. **c** Interactions between CA (Gln1075–Phe1080) in protomer A and PAS2 (Met815–Arg825) and Mod (Lys788 and His792) in protomer B. **d** Conformational change of the loop between CA β4 and β5. The phyB–Pr structure was superimposed onto the phyB-Pfr structure, overlaid with a semi–transparent EM density map. **e** Structural models of the Modulator helices overlayed with a semi-transparent EM density map. **f** The HKRD domain of the Pr dimer is superimposed onto the HKRD domain of Dimer 0 in the phyB-Pfr multimer. The Pr dimer is shown in ribbon representation, while all phyB-Pfr models except Dimer 0 are shown in surface representation.

**Supplementary Table 1.** Data collection statistics.

| sample* | YH-D5 | YH-D5 | WT-0 | WT-D1 | WT-D2 | WT-D5 | WT-L1 | WT-L2 | WT-L5 | WT+PIF6-L2 |
|---|---|---|---|---|---|---|---|---|---|---|
| EM equipment | Krios G4 | Krios G4 | Krios G4 | Krios G4 | Krios G4 | Krios G4 | Krios G4 | Krios G4 | Krios G4 | Krios G4 |
| Magnification | 105000 | 105000 | 105000 | 105000 | 105000 | 105000 | 105000 | 105000 | 105000 | 105000 |
| Voltage (kV) | 300 | 300 | 300 | 300 | 300 | 300 | 300 | 300 | 300 | 300 |
| Detector | Gatan K3 | Gatan K3 | Gatan K3 | Gatan K3 | Gatan K3 | Gatan K3 | Gatan K3 | Gatan K3 | Gatan K3 | Gatan K3 |
| Pixel size (Å) | 0.83 | 0.83 | 0.83 | 0.83 | 0.83 | 0.83 | 0.83 | 0.83 | 0.83 | 0.83 |
| Electron dose (e<sup>-</sup>/Å<sup>2</sup>) | 52 | 51.4 | 55.8 | 55.8 | 55.8 | 51 | 51 | 51 | 51 | 51.4 |
| Defocus range (μm) | –1.2 ~ – 2.0 | –1.2 ~ – 2.0 | –1.2 ~ – 2.0 | –1.2 ~ – 2.0 | –1.2 ~ – 2.0 | –1.2 ~ – 2.0 | –1.2 ~ – 2.0 | –1.2 ~ – 2.0 | –1.2 ~ – 2.0 | –1.2 ~ – 2.0 |
| Number of micrographs | 4,804 | 20,231 | 4,000 | 1,000 | 1,000 | 4,000 | 1,000 | 1,000 | 5,780 | 9,003 |

\*YH-D5, phyB<sup>YH</sup> dark-incubated for five days; WT-0, wild-type phyB (0 day); WT-D1/D2/D5, wild-type phyB dark-incubated for 1/2/5 day(s); WT-L1/L2/L5, wild-type phyB light-incubated for 1/2/5 day(s); WT+PIF6-L2, wild-type phyB light-incubated with PIF6N for two days.

**Supplementary Table 2.** Map reconstruction and model refinement statistics.

| sample | YH-D5 | WT-0 | WT-D5 | WT-L5 | WT+PIF6-L2 |  |
| structure | OPM fiber | Pr dimer | Pr dimer | OPM fiber | OPM fiber | PSM-PIF6 |
|---|---|---|---|---|---|---|
| **Map reconstruction** |  |  |  |  |  |  |
| Resolution (Å) | 3.0 | 3.6 | 3.3 | 3.1 | 2.9 | 3.7 |
| Final number of particles | 516,576 | 163,967 | 267,175 | 155,469 | 501,008 | 92,671 |
| Helical Symmetry |  |  |  |  |  |  |
| Helical rise (Å) | 28.2 |  |  | 28.2 | 28.2 |  |
| Helical twist (°) | 132 |  |  | 132 | 132 |  |
| **Model refinement** |  |  |  |  |  |  |
| R.M.S.D. |  |  |  |  |  |  |
| Bond Length (Å) | 0.003 |  | 0.003 | 0.002 | 0.003 | 0.003 |
| Bond Angles (°) | 0.5 |  | 0.63 | 0.47 | 0.54 | 0.67 |
| Ramachandran plot |  |  |  |  |  |  |
| favored (%) | 96.0 |  | 95.5 | 95.6 | 95.4 | 95.4 |
| allowed (%) | 4.0 |  | 4.5 | 4.4 | 4.6 | 4.6 |
| outliers (%) | 0 |  | 0 | 0.04 | 0.02 | 0 |
| Validation |  |  |  |  |  |  |
| Molprobity score | 1.56 |  | 2.12 | 1.57 | 1.66 | 2.05 |
| Clashscore | 5.26 |  | 9.9 | 4.92 | 6.16 | 8.33 |
| Poor rotamers (%) | 0 |  | 2.4 | 0 | 0.02 | 2.3 |
| Number of non-hydrogen atoms | 39,090 |  | 13,572 | 39,090 | 39,090 | 8,866 |
| Protein residues | 5,000 |  | 1,718 | 5,000 | 5,000 | 1,126 |
| DNA/RNA residues | 0 |  | 0 | 0 | 0 | 0 |
| ligands | 0 |  | 2 | 0 | 0 | 2 |
| PDB ID | 22AC |  | 45DW | 45EU | 45ED | 45ET |
| EMDB ID | 68130 |  | 83204 | 83220 | 83208 | 83219 |

